# The cryoEM structure of the full-length mitotic kinesin HSET/KIFC1, a small and elongated homodimer

**DOI:** 10.64898/2026.12.03.771021

**Authors:** Varun Ramaswamy, Fabienne Beuron, Catarina Felisberto-Rodrigues, Stephen Hearnshaw, Peter Craig McAndrew, Yann-Vaï Le Bihan, Ed Morris, Rob L.M. van Montfort

**Author notes:** Correspondence to Rob van Montfort. Present address: The Institute of Structural and Molecular Biology, Department of Biological Sciences, Birkbeck, University of London, Malet Street, London WC1E 7HX, United Kingdom (Varun Ramaswamy). Present address: School of Molecular Biosciences, 351 Jarrett Building, Garscube Campus, University of Glasgow, Glasgow G61 1QH, United Kingdom (Ed Morris).

## Abstract

Centrosome amplification (CA) in cancer cells causes multipolar spindle formation during mitosis. CA severely impairs cytokinesis and could prove fatal to the cells. In cancer cells, the microtubule-associated kinesin 14 motor protein HSET (KIFC1) is involved in clustering centrosomes, thereby resolving spindle multipolarity and facilitating bipolar mitosis. HSET is a minus-end directed kinesin-14, composed of an N-terminal tail domain, a long coiled-coil stalk and a C-terminal catalytic motor domain. Here, we describe the structure of a full-length human HSET homodimer using cryoEM. Due to the elongated nature and low contrast of the HSET particles, we used initial negative stain experiments followed by cryoEM data collection with a Volta Phase Plate. A careful data processing strategy with manual intervention yielded a density map at ∼8 Å used to fit the HSET dimer. The HSET dimer structure shows an asymmetric arrangement of the motor domains, and a nearly complete stalk domain with a twist caused by the absence of interdomain interactions between the stalk and one of its motor domains. The structure shares similarities with the structure of a Drosophila kinesin 14 Ncd mutant and is consistent with a minus-end directed kinesin that moves along the microtubules via a lever-arm mechanism.

## Introduction

Centrosome amplification (CA) is a common trait of many human cancers and is associated with multipolar mitosis, genomic instability and aneuploidy^1^. CA can initiate tumorigenesis, correlates with poor prognosis, and may increase the metastatic potential in breast cancer^2^. Cancer cells with CA are able to suppress multipolar spindle formation during mitosis by centrosome clustering and formation of a pseudo-bipolar spindle, which allows them to divide normally and thus promotes cancer proliferation^3^.

The human spleen, embryo, and testes protein HSET (also known as KIFC1) is a member of the kinesin-14 family, a class of dimeric microtubule-associated kinesin motor proteins involved in regulation of microtubule organisation and spindle assembly^4^. Studies have shown that HSET depletion induces multipolarity and selectively sensitises CA ER- breast cancer cell lines to cell death^5^ and it has been reported that HSET is essential for centrosome clustering in cancer cells but not for cells with a normal number of centrosomes^6^. This was demonstrated by siRNA knockdown of HSET, which induced multipolar spindles and cell death in MDA-MB-231 and BT549 Triple negative breast cancer (TNBC) cells with CA, but not in HeLa and MCF7 cells which are not centrosome amplified^6,7^. In addition, HSET overexpression has been correlated with poor prognosis and resistance to docetaxel in breast cancer^8^. Moreover, HSET has been identified in a variety of tumour samples from other cancers, including glioblastoma, lung, colon and cervical cancer^9^. In non-small cell lung carcinoma (NSCLC) HSET expression is highly predictive of brain metastasis in both early and advanced disease^10^. Proteomic profiling data showed that HSET is a direct binding partner of CEP215, a pericentriolar matrix protein that is present in microtubule organising centres^11^. In cancer cells with CA the HSET-CEP215 complex promotes the clustering of supernumerary centrosomes in pseudo-bipolar spindles, thus ensuring viable cell division.

Similar to other kinesin-14 motor proteins, HSET uses the energy from ATP-hydrolysis to move along microtubules towards their non-growing minus end^12^. The HSET protein is composed of three functional domains, an N-terminal tail domain, a long coiled-coil stalk domain, and a C-terminal motor domain^13^. The motor domain contains both the catalytic ATP-hydrolysis and microtubule binding sites, which are important for mechanical movements and motor processivity^4^. A short neck region located between the coiled-coil stalk and the catalytic motor functions in regulating HSET’s directionality^4^. Its tail domain interacts with the tubulin E-hook and is thought to be important for constituent binding to microtubules^14^.

HSET localises between microtubules within the spindle of human cells during metaphase, indicating that its role in spindle assembly involves bundling microtubules by crosslinking^15^. In addition, the minus-end directed activity of HSET antagonises the plus-end directed activity of Eg5 (also known as KIF11, kinesin 5 or KSP), a member of the BimC family of kinesin motor proteins^15^. This suggests that the opposing activities of the HSET and Eg5 kinesins, combined with their crosslinking functions, are required to generate a framework of microtubule bundles within the spindle^15^.

Both Eg5 and HSET are considered attractive therapeutic targets for cancer treatment because of their roles in microtubule organisation and spindle assembly^16^. Indeed, several classes of Eg5 inhibitors have been reported and at least nine Eg5 inhibitors have been evaluated in clinical trials^16^. By contrast, only a few HSET inhibitors have been reported^17-19^. Moreover, while the binding mode of the majority of Eg5 inhibitors has been elucidated by X-ray crystallography, confirming them to bind to allosteric sites in the Eg5 motor domain, the binding location and mode of HSET inhibitors is currently unknown. In fact, the only HSET structure deposited in the Protein Data Bank (PDB) is one of the ADP-bound HSET motor domain (PDB ID 5WDH), in which the neck region, known to be important in translating the chemical energy from ATP-hydrolysis into mechanical movement of the motor domains, is not resolved^20^. This paucity of structural information has limited the understanding of HSET’s function at a molecular level, prevented a detailed understanding of the binding modes of reported inhibitors and hindered the design of potent and selective HSET inhibitors.

To improve the molecular understanding of the relationship between HSET’s function and structure, we set out to determine the structure of full-length HSET. In this study, we have initially investigated the apo and ADP-bound structures of full-length human HSET in absence of microtubules using small angle X-ray scattering (SAXS) and negative staining EM, in which we observed an asymmetry in the orientation of the HSET motor domains in both states. We subsequently developed a novel strategy to obtain a 3D reconstruction of full-length HSET in its ADP-bound state at 8 Å resolution, by single particle cryo-electron microscopy (cryoEM) using a Volta Phase Plate (VPP)^21^. Combined with a composite model of an in-house crystal structure of the motor domain and AlphaFold^22^ prediction of the stalk, these studies provide the first view of a full-length minus-end directed kinesin, its global conformational changes and interdomain interactions, which could be important in the mechanics of HSET movement and its role in microtubule organisation. Moreover, our novel strategy to determine the structure of a full-length kinesin could pave the way for higher resolution full-length HSET structures, in the absence and presence of microtubules, suitable for the structure-based drug design of HSET inhibitors.

## Results

### Recombinant full-length HSET is a functional, elongated, 154-kDa homodimer that becomes more conformationally homogeneous upon ADP-binding

To enable HSET structural studies, the availability of recombinant full-length HSET in sufficient yield, of high purity, and well-characterised by biochemical and biophysical methods, is essential. We generated a full-length HSET construct with an N-terminal double Streptavidin tag and HRV 3C protease cleavage site located between the tag and the HSET protein sequence (Strep2-HSET, Figure 1A). The Strep2-HSET construct was expressed in Sf9 insect cells, and the corresponding HSET protein was purified in the apo- and ADP-bound states to a high degree of purity (Figure S1). To confirm that the recombinantly produced HSET had functional activity, we measured the ATPase activity of apo-HSET in the presence of microtubules using an ADP-Glo assay. As this assay was used solely for quality control of recombinant HSET preparations, the ATP concentration was maintained at 100µM, a 1,000-fold molar excess over HSET to prevent it from limiting the rate of the reaction. The ATP turnover increased linearly with time at any given concentration of HSET and the rate of turnover increased proportionally to the concentration of HSET, as indicated by the steeper slopes corresponding to higher concentrations, which confirmed the catalytic activity of the HSET sample (Figure 1B).

**Figure 1:**
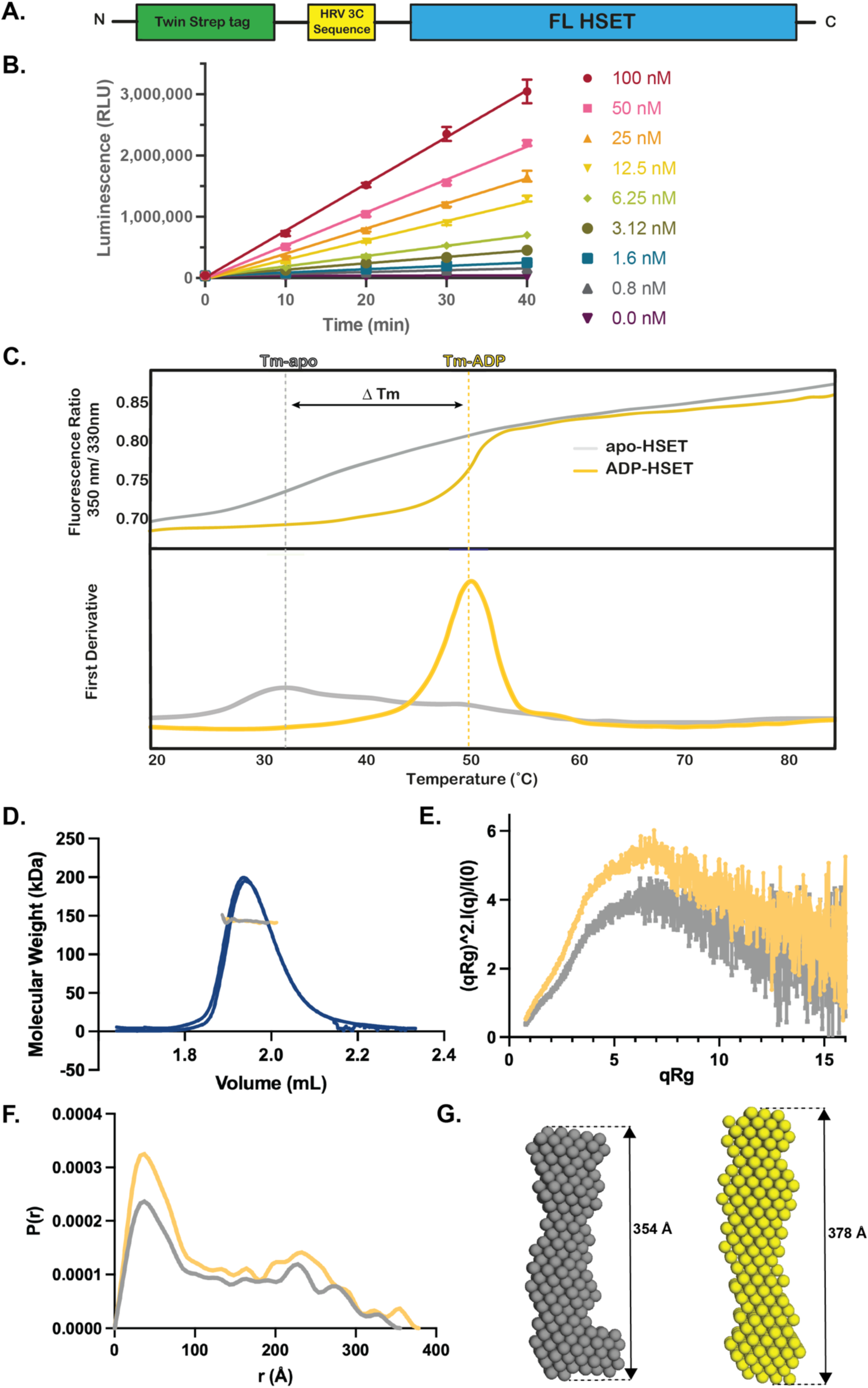
Biochemical and biophysical characterisation of Strep_2_-FL-HSET. (A) The construct used to express and purify recombinant full-length HSET encodes a N-terminal double-Streptavidin tag (green) followed by an HRV 3C protease cleavage site (yellow) and the full-length HSET amino acid sequence (blue). (B) An ADP-Glo assay was used to confirm the ATPase activity of the purified HSET protein in the presence of microtubules. The formation of bioluminescent product was indicated by the detected luminescence measured in Relative Luminescence Units (RLU, Y-axis) and plotted as a function of time (minutes, X-axis) using Prism v11.0.0 (GraphPad Software, USA); the protein was serially diluted to measure the enzymatic activity over the different nanomolar concentrations displayed on the right (nM). (C) Top: NanoDSF melting curves (350/330nm fluorescence ratio curves) showing the unfolding of HSET in the absence (apo-HSET, grey) and presence of ADP (ADP-HSET, yellow) as a function of temperature. Bottom: first derivative plots of the nanoDSF melting curves of HSET in the absence and presence of ADP. Plots were generated using the nanoDSF control software PR.ThermControl (NanoTemper technologies). The melting temperature (*T_m_*) of the respective samples is indicated by dashed lines (apo-HSET in grey, ADP-HSET in yellow). The difference in melting temperature is defined as Δ*T_m_*. (D) Overlay of SEC-MALS profiles for apo and ADP-HSET show the Light Scattering intensity (LS, blue) of the samples eluting from a Superose 6 Increase 5/15 GL size exclusion column; the molecular weight distribution of the samples across the eluted volume range is shown for apo (grey) and ADP-HSET (yellow) respectively. (E) Dimensionless and normalised Kratky plots resulting from analysis of the Guinier region of the SEC-SAXS data to estimate the level of structure in apo (grey) and ADP-HSET (yellow). (F) Pairwise distance distribution P(r) (Y-axis) plotted as a function of interatomic distance “r” (X-axis), resulting from indirect Fourier Transform of the SAXS data, for apo (grey) and ADP-HSET (yellow). (G) Low-resolution envelopes of apo (grey) and ADP-HSET (yellow) by Dummy-atom 3D reconstructions based on the dimensions obtained from the SAXS P(r) function.

To investigate the thermal stability of HSET, its melting curves in the absence and presence of ADP were determined using nanoDSF (Figure 1C). The melting temperature (*T_m_*) of HSET in presence of ADP (*T_m-ADP_* = 50 °C) was 18 °C higher than in the absence of ADP (*T_m-apo_* = 32 °C), which demonstrated that ADP-binding significantly stabilised full-length HSET. In addition, the shape of the respective fluorescence ratio plots and their first derivatives is markedly different. The plot of apo-HSET shows a poorly defined transition in the fluorescence ratio curve, with a broad and low first derivative peak. In contrast, ADP-bound HSET shows a much clearer and steeper transition in the fluorescence ratio curve, corresponding to a sharper, taller, and better defined first derivative peak. As the shape of the fluorescence ratio curve in a DSF experiment can be linked to the conformational homogeneity in the sample^23^, these differences suggested a significant increase in the conformational homogeneity of HSET upon ADP-binding. The molecular weight of both apo- and ADP-HSET were accurately determined by Size Exclusion Chromatography coupled with Multi Angle Light Scattering (SEC-MALS). Both samples showed a narrow molecular weight distribution within the SEC elution peak (Figure 1D). The estimated molecular weight values of 154.7 kDa for apo- and 153.4 kDa for ADP-bound states are consistent with HSET being a homodimer in solution, composed of two monomers of 77.3 kDa each (Table 1).

**Table 1:** Determining the size, oligomeric state, and shape of HSET molecules. The numerical parameters from SEC-MALS and SEC-SAXS experiments on samples of apo- and ADP-bound HSET. The obtained molecular weight values of approximately 150 kDa are consistent with an HSET homodimer, composed of two HSET monomers with a molecular weight of 77.3 kDa as calculated from the amino acid sequence.

| **Method** | **apo-HSET** | **ADP-HSET** |
|---|---|---|
| MW (SEC-MALS) | 154.7 kDa | 153.4 kDa |
| MW (Calculated from SAXS I(0)) | 157 kDa | 138.2 kDa |
| R<sub>g</sub> (SAXS Guinier fit) | 97.4 Å | 98.3 Å |
| R<sub>g</sub> (SAXS Indirect Fourier Transform) | 113.5 Å | 114.8 Å |
| D<sub>max</sub> (SAXS Indirect Fourier Transform) | 354 Å | 378 Å |

The shape and size of the HSET homodimer was further investigated by Size Exclusion Chromatography coupled with Small Angle X-ray Scattering (SEC-SAXS). The analysis from the Guinier regime of the SAXS data (Figure S2) yielded a radius of gyration (Rg) of 97.4 Å for apo-HSET and 98.3 Å for ADP-HSET (Table 1). The molecular weight calculated from the scattering intensity at zero angle I(0) confirmed the homodimeric nature of both apo- and ADP-HSET within a 10% margin of error. For each sample, a pairwise distance distribution function P(r) was calculated from their respective SAXS datasets (Figure 1F), which shows that both apo- and ADP-bound HSET have a predominantly elongated rod-like shape, with D_max_ values of 354 Å and 378 Å, respectively (Table 1). The dome-shaped and tailed appearance of the dimensionless, I(0)-normalised Kratky plots from the apo- and ADP-bound HSET samples is consistent with properly folded but elongated proteins ^24^ (Figure 1E). The plots also highlight the existence of a globular domain, and a certain level of flexibility associated with the apo and ADP-HSET dimers (Figure 1E). From the P(r) curves of the respective HSET samples (Figure 1F), low-resolution envelopes could be constructed which have an elongated shape and appear asymmetric, especially for apo-HSET (Figure 1G).

### Visualisation of full-length HSET using negative stain EM

We anticipated that the unusual, elongated shape of a kinesin combined with the relatively low molecular weight of the HSET homodimer might make it challenging to visualise using cryoEM. Therefore, we first assessed the quality of both apo- and ADP-bound HSET samples for structural studies by visualising HSET under high contrast conditions using negative stain EM. The micrographs of apo- and ADP-bound HSET both displayed a distribution of particles with the appearance of a rod-like stalk emerging from a bulb or a dumbbell, consistent with a dimeric kinesin-14 (Figure 2A, B). The crYOLO particle picking software^25^ was iteratively trained to recognize particles that resemble the shape of the observed HSET particles, using a diameter of 240 Å. For both samples, the extracted molecular images were processed as described in the materials and methods (Figures S3A, B).

**Figure 2:**
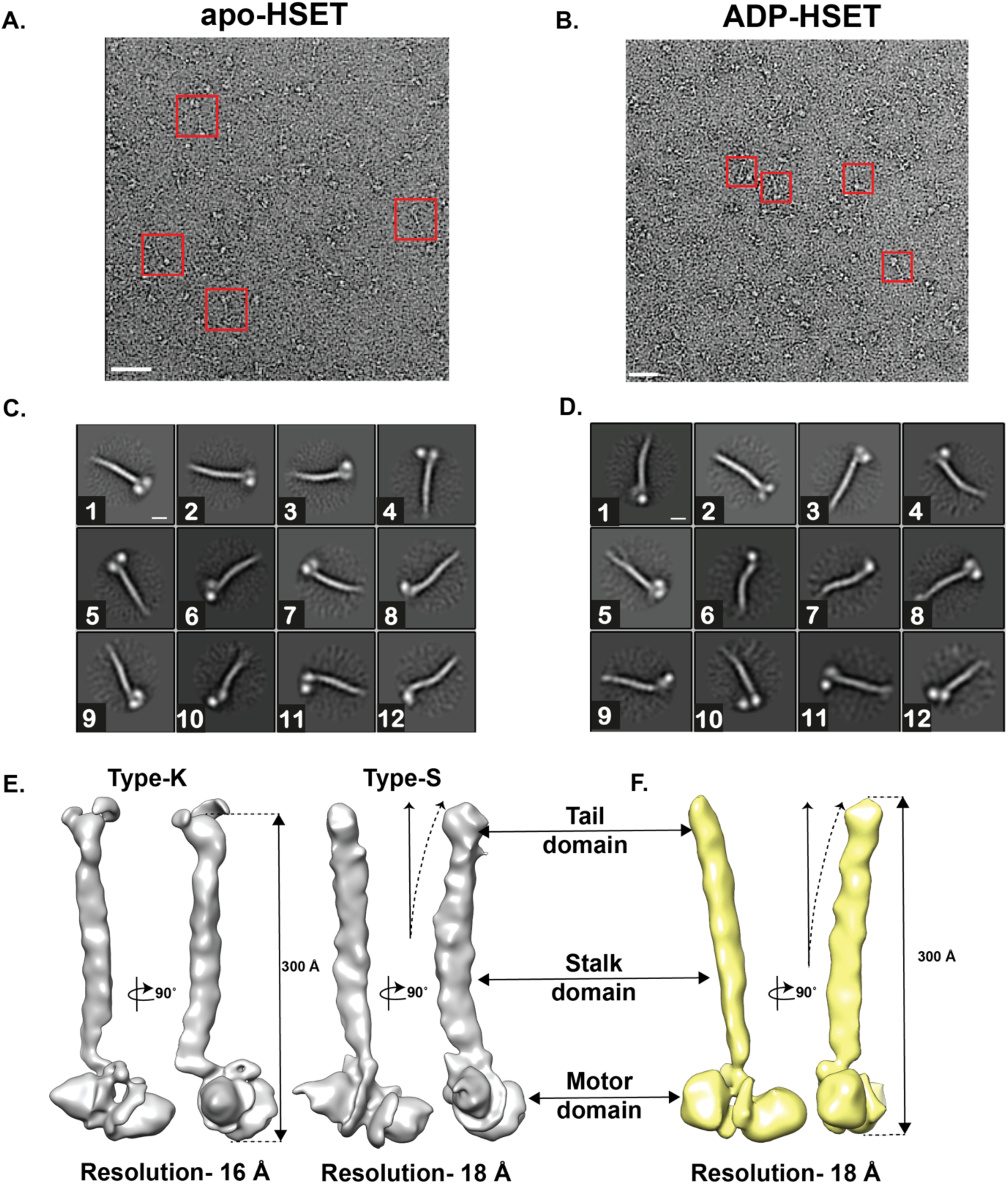
Characterisation of full-length HSET by negative stain EM. Representative negatively stained micrographs (scalebar – 300 Å) (A) of apo-HSET and (B) ADP-bound HSET. HSET was identified and picked from the micrographs based on the characteristic shape of a rod emerging from a dumbbell or bulb. (C, D) The reference-free 2D classes (scalebar – 60 Å) capture the motor and stalk domains of homodimeric HSET as well as the curvature of the stalk and the different orientations of the motor domains. (E, F) Refined 3D reconstructions of apo-HSET in grey and ADP-bound HSET in yellow in orthogonal directions highlight differences in the conformations of the motor, neck, and stalk regions; For apo-HSET, two distinct conformations can be observed labelled type K (kinked neck) and type S (smooth neck). The resolution of the map is indicated below each 3D reconstruction, as estimated by cryoSPARC; curved dotted arrows highlight curvature of the stalk.

The reference-free 2D classes of apo- and ADP-bound HSET both show HSET particles of approximately 270 Å in length and with the quintessential shape of a homodimeric kinesin-14 (Figure 2C, D and S3A, B). The size and shape of the class averaged particles account for the C-terminal motor domains and the entire coiled-coil stalk domain, which is predicted to be about 220 Å long. Furthermore, the classes have sampled a curvature in the stalk domain (for example, Figure 2C: classes 3, 8, 12 and Figure 2D: classes 1, 4, 6, 7), as well as kinks in the stalk-neck region (for example, Figure 2C and 2D: classes 6, 9). A range of different views is present, consistent with the rotation of the motor domains about the axis of the stalk. Most notable are the frontal views that show the motor domain on either side of the central stalk (Figure 2C: class 1 and Figure 2D: class 2) and the rotated view in which one motor domain is partially superimposed on the other (Figure 2C: class 8 and 2D: class 7). Thus, the 2D classes of apo- and ADP-HSET highlighted subtle structural details and provided sufficient information to proceed to 3D-reconstructions.

Ab-initio 3D reconstructions were generated from a subset of particles and used to further improve the sampling of particle orientations in the dataset through reference-based 2D classification (Figure S3A, B). This 2D classification enabled the visualisation of HSET particles with a length of approximately 300 Å. Subsequent 3D classification of the particles resulted in 3D maps representing two predominant conformations of apo-HSET (named K for kinked neck and S for smooth neck) and one of ADP-HSET, which were refined to respective nominal resolutions of 16, 18 and 18 Å using cryoSPARCv3.3^26^(Figure 2E, F). The refined maps of both apo- and ADP-bound HSET encompass the entire motor and stalk domains as well as a part of the N-terminal tail domain (Figure 2E, F). These maps highlight unique structural distinctions between the asymmetry of the motor domains relative to each other and the stalk, the conformation of the neck linker, and the curvature of the stalk.

### CryoEM experiments on ADP-bound HSET show increased detail in the motor and stalk domains

To obtain higher resolution data, initial cryo-grids of apo-HSET and ADP-HSET were prepared using unsupported Quantifoil™ grids. However, we could not identify the HSET dimer due to poor contrast in the low frequency range and difficulties in establishing the appropriate sample density. We therefore decided to use the optimal HSET concentration, grid-type, and the ∼20 Å thick carbon support film from the negative stain EM experiments, as starting conditions for our cryoEM experiments. However, for apo-HSET the data was insufficient to recover details beyond those observed in negative stain maps. Therefore, we carried out all further cryoEM experiments on the ADP-bound HSET sample. Cryo-grids of ADP-HSET were imaged on a Titan-KRIOS using a VPP used to generate phase contrast^21^. Figure 3A shows a typical high contrast micrograph imaged with an applied phase shift of 0.5π rad (90°), which corresponds to maximal phase contrast^27^. Iterative reference-free 2D classification in RELION-3.1.3 improved the resolution of the 2D classes to approximately 10 Å, revealing alternative dark and bright regions in the stalk domain which correspond to the turns in the coiled-coil (Figure S4). To improve particle alignments, a circular mask of 200 Å diameter was used in subsequent rounds of classification, limiting the data from the coiled-coil stalk to a single pitch (Figure 3B). The resulting classes showed an increased internal detail in the motor domains and revealed the individual *α*-helices within the coiled-coil stalk domain (Figure 3B). Intriguingly, in all classes one of the motor domains, motor-A, (Figure 3B) is consistently better resolved than the other, motor-B (Figure 3B). Moreover, the better resolved motor-A has two density connections to the neck linker (N, Figure 3B), compared to one in the poorly resolved motor-B.

**Figure 3:**
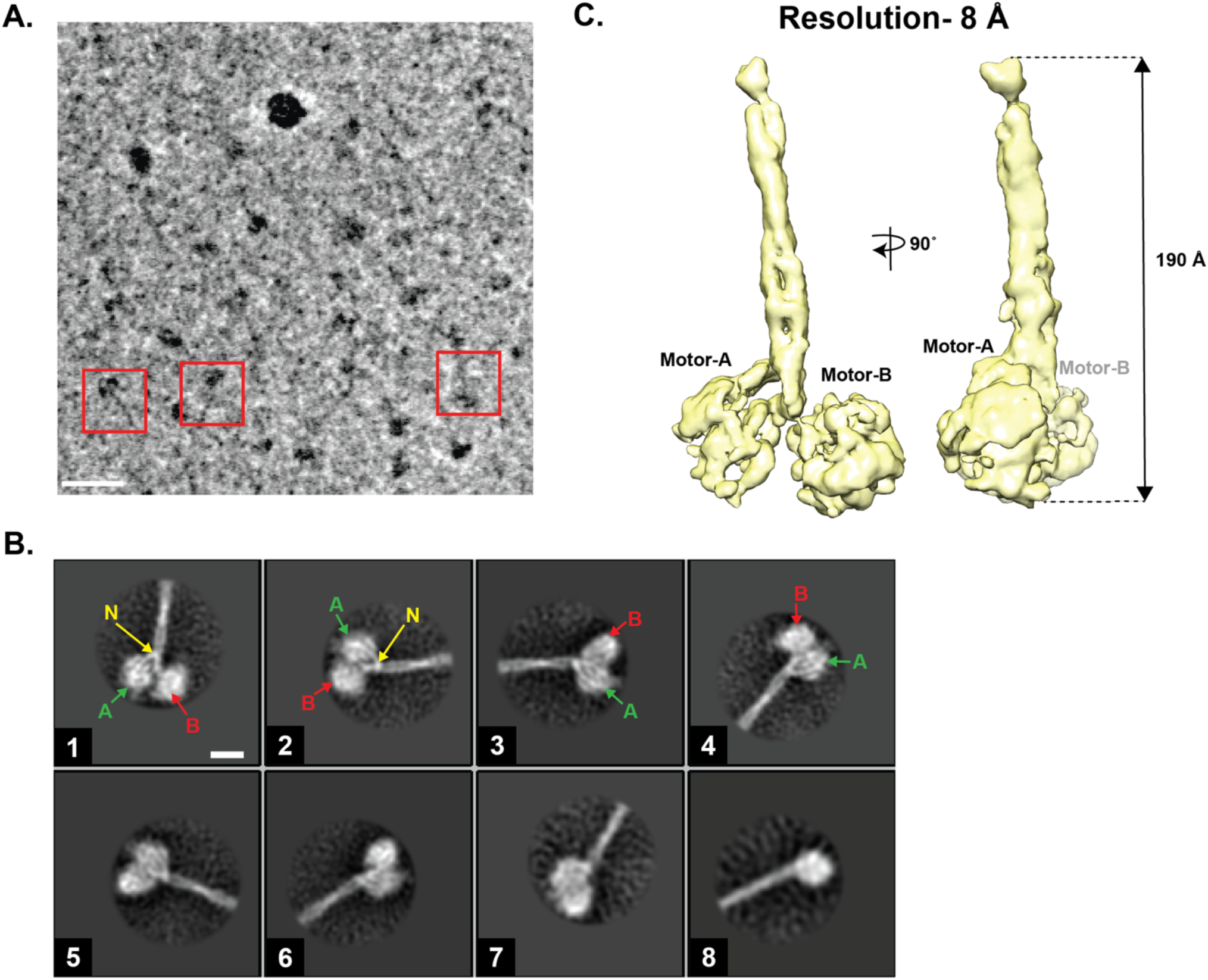
ADP-HSET resolved to ∼8 Å by cryoEM. (A) Representative cryo-electron micrograph (scalebar-300 Å) showing picked particles of ADP-HSET; micrograph was acquired at a phase shift of ∼0.5π rad and denoised with custom JANNI model to train the crYOLO picking model iteratively. (B) Reference-free 2D classes (scalebar – 50 Å) obtained using a circular mask of 200 Å diameter highlight secondary structure details to a resolution of 8.6 Å; HSET subunits show a well-resolved motor domain-A that shares a second connection with the neck (N) linker next to a poorly resolved motor-B. (C) Front and side views of final refined map of ADP-HSET with a total length of 190 Å resolved up to 8 Å; the map retains the asymmetry between the motor domains and the additional connection of the resolved motor to the neck.

In an initial 3D reconstruction, the same circular mask was applied, but poor signal-to-noise ratio inherent to the data prevented accurate 3D alignment of the HSET particles, resulting in noisy featureless maps with inflated resolution estimates. To limit the contribution of noise in the alignment, the particles were subjected to iterative 3D refinement using progressively finer sampling of angles and shifts followed by additional steps to correct the alignment of particles trapped in an incorrect local minimum (Figure S4), which yielded a final 8 Å map of ADP-bound HSET (Figure 3C). The limited resolution was partly due to significant preferred orientation of the particles leading to a density with anisotropic resolution. Nevertheless, the map showed most of the coiled-coil stalk domain, up to a length of 190 Å, as well as the two motor domains located on either side of the stalk domain. It also preserved the asymmetry observed between the motor domains and the additional connection between the stalk and the better resolved motor domain.

### A composite model of the ADP-bound FL-HSET homodimer

Using the 8 Å cryoEM density map, we generated a composite model of homodimeric HSET by flexibly fitting an AlphaFold^22^ predicted model of the dimeric stalk domain using NAMDINATOR^28^ and by rigid body fitting two copies of the in-house crystal structure of the ADP-bound HSET motor domain in the respective densities of the two motor domains, motor-A and motor-B, using UCSF Chimera^29^. The resolution of the cryoEM density enabled us to model the coiled-coil stalk as well as the global positions of each motor domain with respect to each other and the stalk (Figure 4). As the details in motor-A are much better resolved than in motor-B, we could obtain an unambiguous orientation of the motor domain crystal structure in the corresponding motor-A cryoEM density. In contrast, the density for motor-B is less well resolved and therefore we used three reported structures of kinesin-14 Ncd to generate the most plausible fit of motor B. For the monomeric Ncd structure (PDB-2NCD^30^), we fitted two copies into the HSET map ensuring that both stalk and motor domains matched the HSET density. By contrast, the fits of the dimeric Ncd structures (PDB-1CZ7^31^ and 1N6M^32^) were based on the fit of their motor-A domains, as its fit is unambiguous due to the better resolved density. This constrained the positions of motor-B in the two dimeric structures and together with the fitting of the monomeric 2NCD structure yielded a single position for motor-A and three different positions for motor-B. We superimposed the HSET crystal structure on the unique motor-A position and on each of the three motor-B positions and optimised the fit of the HSET motor domain coordinates to the cryoEM density using the UCSF Chimera’s Fit-In-Map tool^29^. This yielded nearly identical positions for motor-A (Figure S5A), as confirmed by the high correlation coefficients between the optimised coordinates and the density (Table 2). The optimised fits of three motor-B positions were more ambiguous (Figure S5B), which is reflected by their lower correlation coefficients as compared to those for motor-A. Between them, the correlation coefficients differed only slightly but with a value of 0.61 the 2NCD-based fit was the highest as compared to coefficients of 0.59 and 0.57 for the respective 1CZ7 and 1N6M based fits (Table 2).

**Figure 4:**
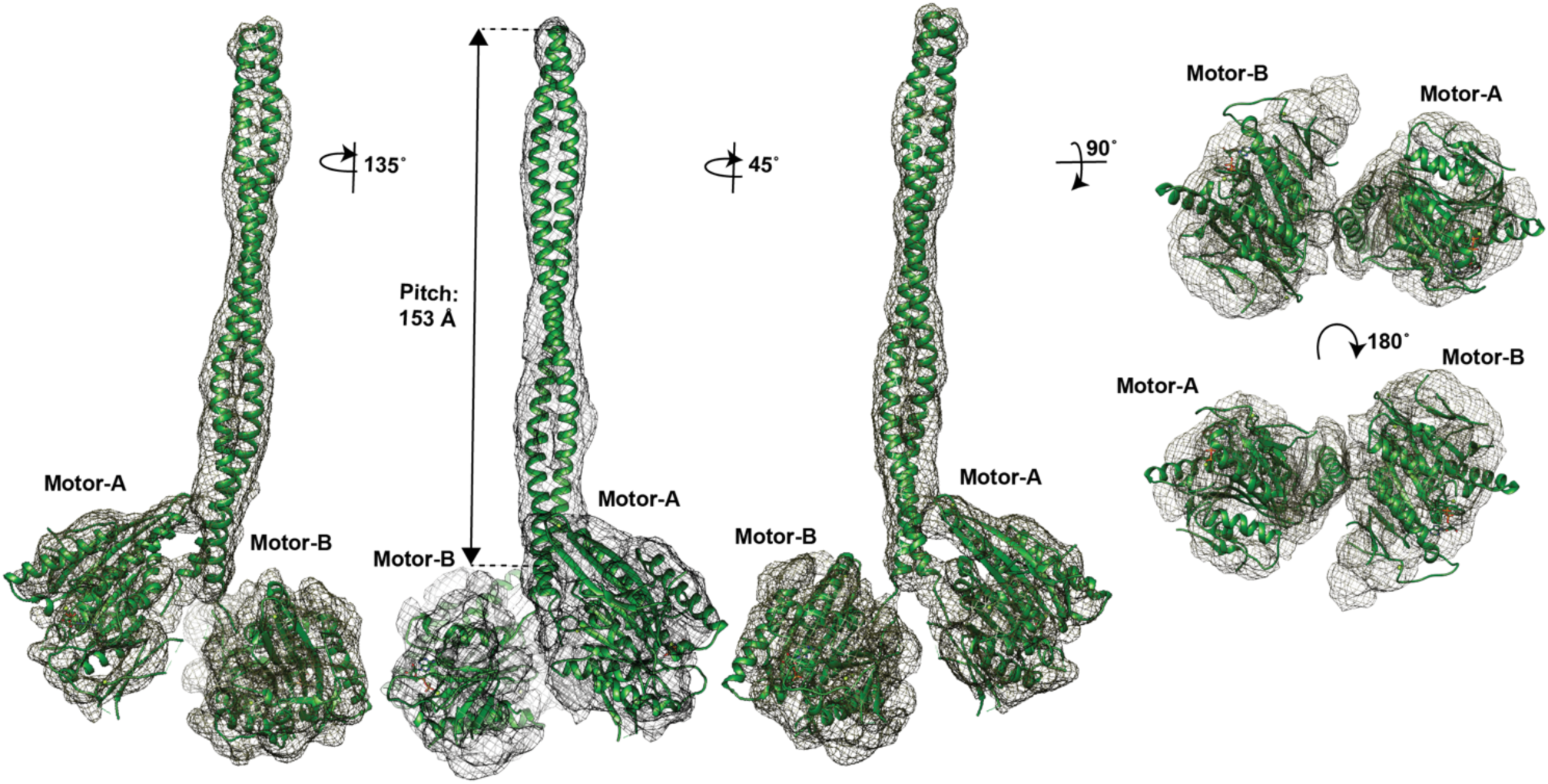
The composite FL-HSET model fitted into the ADP-HSET cryoEM map. Composite model of HSET generated by fitting an in-house crystal structure of the HSET motor domain at 1.9 Å resolution into the respective motor domain densities of the HSET homodimer, and flexibly fitting the neck-linker and coiled-coil up to a single pitch from the AlphaFold^22^ prediction of FL-HSET into the cryoEM map sharpened by DeepEMhancer^33^; The fitted model (green) is displayed in different orientations depicted by their angles of rotation relative to the preceding view; map shown as mesh and model shown as cartoon.

**Table 2:** Comparative fitting analysis of HSET motor-A and motor-B. Correlation coefficients calculated by fitting the two HSET motor domains to the sharpened cryoEM density map of FL ADP-HSET. For each motor domain, the first column shows the correlation coefficients of the initial fit of the HSET motor domain crystal structure based on its superposition on the motor domains in the fitted Ncd structures. The second column shows the corresponding correlation coefficients after optimisation using the UCSF Chimera’s Fit-In-Map tool^29^.

| **HSET Structure** | **Motor-A** |  | **Motor-B** |  |
|  | **Before** | **After** | **Before** | **After** |
|---|---|---|---|---|
| PDB: 2NCD | 0.65 | 0.74 | 0.59 | 0.61 |
| PDB: 1CZ7 | 0.68 | 0.74 | 0.58 | 0.59 |
| PDB: 1N6M | 0.62 | 0.73 | 0.52 | 0.58 |

Additionally, the fit based on the 2NCD structure positioned the N-terminal start of the HSET motor-B (residue 311) closer to the C-terminal end of the corresponding helix of the stalk (residue 310) than the other fitted orientations (Figure S5C). This makes the 2NCD-based orientation of motor-B the most plausible of the three and therefore this motor-B position was selected to construct the composite model of the HSET dimer. However, we recognise that the poorly resolved density of motor-B is most likely an average of multiple conformations present in the cryoEM dataset. Due to the resolution of the map, the connection between the motor domains and the coiled-coil stalk domain could not be modelled and individual amino-acid side chains could not be resolved. We therefore truncated the side chains of all residues, except glycines, to their Cβ-atoms, prior to geometry regularisation and rigid body refinement in PHENIX^34^.

### Structural analysis of the composite FL-HSET structure

The final model comprises a nearly full-length HSET dimer consisting of the two motor domains: motor-A and motor-B, and a coiled-coil stalk domain with a pitch of 153 Å and total length of approximately 190 Å encompassing two cross-over repeats (Figure 4, 5A). The orientation of the two motor domains confirms the asymmetry observed in our negative stain data. To illustrate the features of our composite FL-HSET dimer structure, we superimposed it onto an AlphaFold v2.0^22^ model of the FL-HSET dimer, which has a 2-fold symmetric arrangement of the motor domains about the axis of the stalk (Figure 5A). The superposition, based on the motor-A domains only, showed a nearly identical orientation of the motor-A domains with respect to the coiled-coil stalk domain. Compared to the symmetric AlphaFold model, the asymmetry in the experimental cryoEM structure is clearly visible in the position and orientation of its motor-B domain, even though it could not be fitted with high accuracy due to the resolution of the map. This positional difference is reinforced by a shift in its calculated centre of mass as compared to the motor-B of the AlphaFold model (Figure 5A, right). In addition, the coiled-coil stalk domain in the AlphaFold model adopts a straight conformation. In contrast, both alpha helices of the stalk domain in the composite cryoEM structure display a curve in the region near Glu327 which results in a stalk domain conformation which diverges from the straight AlphaFold stalk by an angle of approximately 20° (Figure 5A, centre).

**Figure 5:**
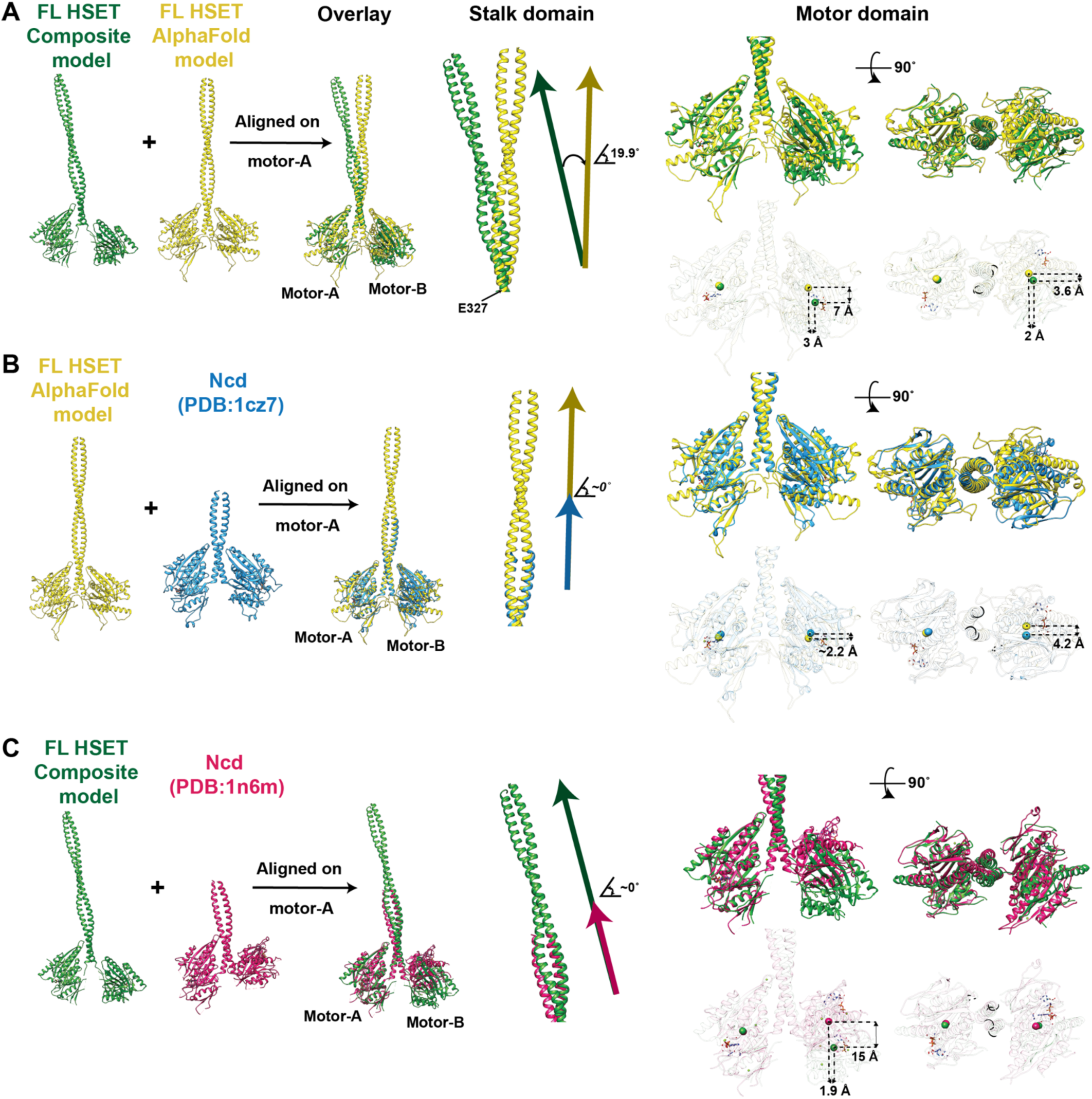
Structural comparison of the FL-HSET composite model with an AlphaFold model and kinesin-14 crystal structures. Pairwise structural overlays (left) of homodimeric kinesin-14 structures: (A) The asymmetric composite cryoEM structure of FL-HSET dimer (green) versus a symmetric AlphaFold model of FL-HSET (yellow). (B) Dimer 1 (blue) from a *Drosophila melanogaster* Ncd structure (PDB ID 1CZ7) versus the AlphaFold model of FL-HSET (yellow). (C) The asymmetric composite cryoEM structure of FL-HSET versus a structure of an Ncd mutant (pink) that uncouples microtubule binding from ATP-hydrolysis (PDB ID 1N6M). All superpositions were carried out on the motor-A domains. The angles between respective stalk domains (centre) are highlighted and the relative displacements between the centres of mass of the motor domains (right) are shown.

To analyse our human HSET structure in the context of other minus-end directed kinesins, we compared it with the published structures of the *Drosophila melanogaster* kinesin-14 Ncd. While all reported kinesin-14 Ncd crystal structures are either dimers with truncated stalk domains or comprise only their microtubule-bound motor domains ^35,36^, our composite HSET cyoEM structure is the first known example of an experimental microtubule-free kinesin 14 with an almost complete stalk. Indeed, the Ncd structures with PDB ID codes 2NCD, 1CZ7, and 1N6M do not contain complete stalk domains, but are all ADP-bound and represent different positions of the two motor domains with respect to each other and to the coiled-coil stalk domain. The 2NCD structure consists of a homodimer in which the two NCD monomers (residues 281-700) are related by a crystallographic 2-fold axis along the coiled-coil stalk domain. In this structure both motor domains interact intimately with the neck region and stalk domain via a series of polar and hydrophobic interactions^30^. The crystal structure with PDB ID 1CZ7 contains two independent Ncd dimers, dimer 1 and dimer 2^31^. In dimer 1, the neck region and about a third of the stalk domain (residues 295-346) is resolved, whereas in dimer 2 the neck region is visible, but only a small part of the stalk domain (residues 320-346) is included. Although both dimers lack an exact two-fold symmetry, with motor-B in dimer 1 rotated by approximately 10° and motor-B in dimer 2 by about 2°, their conformational architecture remains broadly similar to that observed in the symmetric 2NCD structure. In addition, the conformation of the stalk domain in dimer 1 is similar to the straight conformation of the HSET AlphaFold model which is consistent with the conservation of the interdomain contacts between its motor-B and stalk domains (Figure 5B)^31^.

By contrast, the crystal structure of an Ncd mutant that uncouples microtubule binding from nucleotide hydrolysis (PDB ID 1N6M) has an asymmetric domain arrangement in which motor-B is rotated by approximately 75° relative to motor-A^32^. This is accompanied by a rotation of the stalk and neck region caused by a disruption of the interactions between motor-B and the stalk domain. Superposition of our composite FL-HSET and the 1N6M mutant Ncd dimer structures on their motor-A domains shows a difference in the position and orientation of their motor-B domains, as confirmed by the difference in their calculated centres of gravity (Figure 5C, right). However, even though the resolution of the map did not allow unambiguous fitting of the HSET motor-B domain, it can be concluded that its interactions with the stalk domain are disrupted in a similar manner as in the mutant Ncd structure. The superposition also shows that in both the mutant Ncd and the HSET dimers, the stalk domains adopt a very similar curved conformation (Figure 5C), consistent with the lack of interactions between their respective motor-B and the stalk domains. Thus, our asymmetric ADP-loaded human HSET dimer structure captures an asymmetric conformation broadly consistent with the dimer structure of the Drosophila Ncd mutant.

## Discussion

Negative stain EM 3D reconstructions provided a first glimpse of the FL-HSET dimer, which revealed three distinctly shaped HSET conformations, two of apo-HSET and one of ADP-bound HSET. All three HSET 3D reconstructions were consistent with the low-resolution envelopes obtained from the SAXS experiments and showed a FL-HSET dimer with its motor domains asymmetrically positioned relative to the stalk. In addition, the negative stain EM results provided confidence to initiate cryoEM experiments aimed at determining a more detailed FL-HSET cryoEM structure. However, in initial cryoEM experiments using unsupported Quantifoil™ grids, we could not identify the HSET dimer due to poor contrast at the low frequency range and difficulty in establishing the appropriate sample density. The poor contrast was caused by the weak scattering of the HSET molecules. We therefore decided to use the optimal HSET concentration and the Quantifoil™ grids with a carbon support film from the negative stain EM experiments, as starting conditions for our cryoEM experiments. Unfortunately, these were unsuccessful, most likely due to background scattering from the carbon support film. However, imaging the grids using a VPP to enhance low frequency contrast resulted in readily identifiable molecular images of the FL-HSET dimer, enabling effective grid screening and 3D analysis.

Our next challenge was to obtain a sufficient number of high-quality images^27^. A VPP works by introducing a phase shift in the scattered electrons to modify the phase contrast, which is converted to amplitude contrast in the recorded images. The applied phase shift increases with successive exposure over a series of recorded images, with an optimal value at 0.5π rad (90°). However, when the phase shift falls in a range of 0.5π-π rad (90-180°), molecular images become progressively blurred with a rising divergence of the experimental CTF from the theoretical models^27^. In the FL-HSET data collection, the inconsistent development of the applied phase shift led to more than 50-65% blurred and unusable micrographs. In turn, this resulted in a low number of usable images, which limited the resolution of the cryoEM maps to approximately 8 Å. Nevertheless, our results suggest considerable potential for the use of a carbon support film/VPP approach to image challenging low contrast samples. A key factor in analysing the VPP FL-HSET cryoEM data was the optimisation of the processing pipeline. Initial 2D classification was based on the parameters essential for accurate alignment and reconstruction of detailed features in the previously collected negative stain data. The use of a 200 Å mask was critical to minimise contributions from neighbouring particles. For the 3D analysis, starting with coarse alignment parameters, which were progressively refined over multiple rounds of alignment whilst using the poses from one round as priors for the next, proved essential in improving the resolution from ∼15 to ∼10 Å. However, inspection by reference-based 2D classification revealed that 43% of the particles did not match the predominant orientation of the particles. This misalignment was corrected by manually changing the PSI angles of erroneous particles by arbitrary values to perturb them from the local minima prior to realignment with the rest of the dataset. A final refinement of these modified angular assignments along with the aligned particles improved the resolution to ∼8 Å, resolving the density of both strands of the elongated and curved coiled-coil up to a whole helical pitch of 153 Å (Figure 4).

These results show that small, elongated and flexible protein complexes on a carbon support film and imaged using a VPP can be analysed to a resolution showing detailed secondary structure through careful manual curation. We anticipate that in the future, better results can be obtained using the VPP, for example by the published suggestion of feeding back the on-line CTF estimation to the automated advancement of the VPP position^27^, coupled with the development of CTF models that better match practical behaviour of the VPP with high phase shifts. In addition, recently developed laser phase plate (LLP) systems offer the advantages of the VPP, while effectively eliminating the issues associated with varying phase shift, among others^37^. Therefore, a more general availability of LLP systems will most likely facilitate the structural analysis of challenging low contrast samples such as our FL-HSET dimers.

Due to the challenges associated with crystallising non-globular, elongated and flexible target proteins, or visualising them using cryoEM, the structural information for the kinesin-14 family has historically been limited to the catalytic motor domains in the presence^35,36,38-40^ or absence of microtubules^20,30-32^. In this study, we sought to determine a three-dimensional structure of the full-length kinesin-14 family HSET (KIFC1) to understand the interplay of the motor domains with the coiled-coil stalk and N-terminal tail domain. The negative stain experiments revealed three distinct FL-HSET particles that all show an asymmetry in the position of the motor domains with respect to the stalk. The 8 Å cryoEM map of ADP-loaded FL-HSET provided more details and confirmed the asymmetric arrangement of the motor domains. The asymmetry was also present in the quality of density of the motor domains, which showed sufficient detail to allow unambiguous fitting of motor-A. By contrast, the density for motor-B was ambiguous and its fit was based on calculated real space correlation coefficients of optimised fits obtained from three different starting points. While a higher resolution density map might allow a more accurate determination of the position and orientation of motor-B, the ambiguous motor-B density may reflect multiple motor-B orientations linked to the absence of the interdomain motor-stalk interactions in the more symmetric Ncd crystal structures. It is important to note that while the fitted position of the FL-HSET motor-B is different from the position of the motor-B domain in a published asymmetric crystal structure of a *Drosophila melanogaster* Ncd mutant (PDB ID 1N6M) that uncouples microtubule binding from ATP-hydrolysis, the asymmetry in both the HSET and Ncd structures correlates with an absence of interdomain interactions between their respective motor-B and stalk domains. For Ncd, the asymmetric conformation was linked to a higher binding affinity for ADP in motor-A versus a weaker and unstable ADP-binding in motor-B^32^, something that had been observed previously in biochemical studies of Ncd^41,42^. Unfortunately, the low-resolution map of our ADP-loaded human FL-HSET structure does not allow experimental confirmation of bound ADP molecules to its respective motor domains. However, the similarity in the asymmetric HSET motor domain arrangement, combined with the absence of interdomain motor-B/stalk interactions, suggests that a similar difference in ADP-affinity.

Comparison of the stalk domains of FL-HSET and mutant Ncd structures shows that while nearly the whole HSET stalk domain is visible compared to approximately a third of the Ncd stalk, their conformations contain a similar twist as a result of the absence of interdomain interactions between their motor-B and stalk domains. As was postulated for the Ncd structure, the orientation of the stalk domain resulting from the twist is consistent with that of a minus-end directed kinesin^32^. In addition, the region of the HSET stalk domain N-terminal to the twist (residues 285-203) adopts a straight and rigid conformation that is in keeping with the hypothesis that movement along the microtubules in minus-end directed kinesin-14 family members occurs via a lever arm mechanism with the stalk domain acting as a single rigid domain and lever arm^39,40^.

In summary, this study describes the first structure of the kinesin-14 HSET (KIFC1) with a nearly complete stalk domain, resulting from cryoEM data collected using a VPP. The low-contrast elongated FL-HSET particles represented a substantial data processing challenge, but with a careful processing strategy combined with significant manual intervention, an ∼8 Å map could be obtained with sufficient detail that allowed fitting of a composite model and subsequent comparison with other kinesin-14 structures. We hope this study will facilitate the determination of higher resolution full-length human HSET cryoEM structures that can provide increasing insights into the mechanics of this minus-end directed kinesin.

## Materials and Methods

### Cloning, expression, and protein purification

#### Full-length HSET

The Strep_2_-HSET construct was generated by In-Fusion Cloning (Takara Bio, Boston, USA). A PCR amplicon encoding residues 2 to 673 of human HSET (UNIPROT: Q9BW19) was inserted into a pFastBac vector, modified to encode an N-terminal double StrepII tag^43^ followed by a HRV 3C protease site. Both vector and insert were digested with NdeI and EcoRI restriction enzymes.

Recombinant baculovirus were generated according to Bac-to-Bac protocols (Thermo Fisher Scientific). Sf9 insect cells were grown at 27 °C, in shaker flasks with sf-900 II SFM media (Thermo Fisher Scientific) to a cell density around 2x10^6^ cells per mL and infected with sufficient virus to cause growth cessation within 24 hours. Cultures were harvested 72 hours post infection by centrifuging at 4,000 rpm for 20 minutes using a JLA8100 rotor (Beckmann, Brea, USA) and cell pellets were stored at -80 °C.

For the purification of Strep_2_-HSET, 10 g of cell pellets were re-suspended in 50 mL of lysis buffer composed of 20 mM HEPES pH 7.5, 500 mM NaCl, 1 mM TCEP, 5 % (v/v) glycerol, 1x complete Ultra EDTA-free protease inhibitor tablet (Roche, Welwyn Garden City, UK), 1 mM MgCl_2_ and 12.5 U/mL of Benzonase nuclease (Millipore Ltd., Hertfordshire, UK). Cells were lysed by sonication (18 cycles of 5 seconds on, 55 seconds off, at 50% amplitude), followed by centrifugation at 21,500 rpm for 55 minutes at 4 °C, using a Beckmann-JA25.50 rotor. The supernatant was filtered using a 1.2 μm syringe filter and loaded onto a 5 mL StrepTrap HP affinity column (GE Healthcare, Buckinghamshire, UK) pre-equilibrated in Strep buffer A (20 mM HEPES pH 7.5, 500 mM NaCl, 1 mM TCEP, 5% (v/v) glycerol) at 1 mL/min, followed by a 5 CV wash at 3 mL/min in the same buffer. The protein was eluted using 5 CV Strep-buffer B (buffer A with 3 mM Desthiobiotin) at 2 mL/min. Eluted fractions were analysed by SDS-PAGE and fractions containing Strep_2_-HSET were pooled and concentrated to a volume of 500 µL prior to Size Exclusion Chromatography (SEC, GE Healthcare) performed at a flowrate of 0.5 mL/min using a Superose 6 Increase 10/30 GL column (GE Healthcare). To obtain apo-Strep_2_-HSET a running buffer consisting of 20 mM HEPES pH 7.5, 400 mM NaCl, 1 mM TCEP and 5% (v/v) glycerol was used. For ADP-bound Strep_2_-HSET, the above running buffer was supplemented with 50µM each of MgCl_2_ and ADP, which were also added to the pool of fractions eluted from the StrepTrapHP column at final concentrations of 0.5 mM each, before concentrating and loading onto the SEC column. For both samples, the eluted fractions were analysed by SDS-PAGE and stored at 4 °C.

#### HSET motor domain

The construct of the HSET motor domain (residues 307-663 with a T368P mutation) in an insect cell expression vector was a gift from Cheryl Arrowsmith (Addgene plasmid # 25253; http://n2t.net/addgene:25253; RRID:Addgene_25253).

Sf9 cells (Thermo Fisher Scientific) were grown at 27 °C, in shaker flasks with Insect-XPRESS media (Lonza, Basel, Switzerland) to a cell density around 2x10^6^ cells per mL and infected with sufficient virus to cause cessation of cell growth within 24 hours. Cultures were harvested 48 hours post infection by centrifuging at 4,000 rpm for 20 minutes using a JLA8100 rotor (Beckmann, Brea, USA) and cell pellets were stored at −80°C.

Cells were lysed by sonication (18 cycles of 5 seconds on, 55 seconds off, at 50% amplitude), followed by centrifugation at 21,500 rpm for 55 min at 4 °C, using a Beckmann-JA25.50 rotor, and filtration using a 1.2 µm syringe-driven filter. The supernatant was loaded onto a HisTrap column (GE Healthcare), washed with 50 mM Tris pH 7.5, 500 mM NaCl, 1 mM TCEP, 5% (v/v) glycerol and 10 mM imidazole until the UV trace returned to baseline. His_6_-HSET was eluted in 18 mL steps using 50 mM Tris pH 7.5, 500 mM NaCl, 1 mM TCEP, 5% (v/v) glycerol with increasing concentrations of imidazole (40 mM, 80 mM, 160 mM and 250 mM). Fractions from the 80 mM, 160 mM and 250 mM imidazole elution steps were pooled, concentrated to a volume of 15 mL using spin concentrators and loaded onto a 26/60 Superdex S75 column (GE Healthcare) in buffer containing 50 mM Tris pH 7.5, 200 mM NaCl, 2 mM TCEP, 5% (v/v) glycerol. Protein-containing fractions were pooled and 1 mM ADP and 0.1 mM MgCl_2_ were added prior to concentration to 10 mg/mL and storage at -80 °C.

### ATPase Activity Assay

The ATP hydrolysis activity of HSET was measured using the ADP-Glo^TM^ Max Assay system (Promega, Southampton, UK) performed in a PROXIPLATE 384 PLUS WHITE plate (PerkinElmer, Buckinghamshire, UK). Each well contained a total assay volume of 20 μL, comprising 5 μL of reaction components (HSET, Microtubules and ATP), 5 μL of ADP Glo Reagent and 10 μL of Kinase Detection Reagent. Concentrations of Strep_2_-HSET in the 5 μL reaction mixture were varied from 0.8 nM to 100 nM in two-fold increments in a buffer composed of 40 mM HEPES pH 6.8, 20 mM MgCl_2_, 0.5 mM EGTA, 0.2 mM Triton X-100 and 2 mM DTT. ATP hydrolysis was carried out in the presence of 100 μM ATP and 0.07 mg/mL microtubules (Cytoskeleton Inc, Universal Biologicals). The reaction was stopped by the addition of ADP-Glo reagent in separate wells every 10 minutes for an hour. Fluorescence was observed by the addition of Kinase Detection reagent and measured using an Envision 2013 MultiLabel Reader (PerkinElmer) with an excitation wavelength of 340 nm and emission wavelength of 450 nm. Fluorescence data was analysed using Prism v11.0.0 (GraphPad Software, USA).

### Differential Scanning Fluorimetry (DSF)

ADP binding to Strep_2_-HSET was studied by label-free Differential Scanning Fluorimetry, also referred to as nanoDSF^23^, using a Prometheus NT.48 (NanoTemper Technologies, Munich, Germany). Melting curves for apo- and ADP-bound Strep_2_-HSET were obtained by loading separate nanoDSF Grade Standard Capillaries with respective protein samples at 25 µM concentration. Both samples were subjected to a temperature increase from 20 °C to 95 °C in steps of 1 °C/minute for 75 minutes. Fluorescence emission from tryptophan after UV excitation at 280 nm was collected at 330 nm and 350 nm. Melting curves were obtained by plotting the ratio of the fluorescence intensities at the two wavelengths and the first derivative of the ratio as functions of temperature by the control software PR.ThermControl (NanoTemper Technologies, Munich, Germany). Thermal stability parameters such as *T*_m_ (melting temperature) and Δ*T*_m_ (difference in *T*_m_ of the samples) were also calculated from the curves by PR.ThermControl.

### Estimation of Oligomeric State by SEC-MALS

Size exclusion chromatography coupled with multi-angle light scattering (SEC-MALS) experiments for apo- and ADP-bound Strep_2_-HSET were performed using an Agilent HPLC system coupled with a mini-DAWN Helios Light Scattering detector, that measured the scattering of the light generated by a laser of wavelength 658 nm, and an Optilab Refractive Index detector (Wyatt Technologies, Santa Barbara, USA). Respective apo- and ADP-bound Strep_2_-HSET samples of 100 μL at a concentration of 22 μM were separated by a Superose 6 Increase 5/15 GL SEC column (GE Healthcare) at a flow rate of 0.25 mL/min. The running buffers contained 20 mM HEPES buffer at pH 7.5 and 200 mM NaCl, with an additional 1 mM TCEP and 5 % (v/v) Glycerol for apo-HSET and 0.1 mM each of MgCl_2_ and ADP for ADP-HSET. The data were analysed by the ASTRA v7.3 software to calculate the molecular weight at every position of the SEC chromatograms for both forms of HSET.

### Small Angle X-ray Scattering (SAXS)

All Small Angle X-ray Scattering experiments were carried out on the B21 beamline at Diamond Light Source (Harwell Science and Innovation Campus, Didcot, UK) at a wavelength of 0.95 Å (13 keV). The scattered photons were collected within a scattering vector (q) range of 0.0026-0.34 Å^-1^, on a detector that was positioned 3.7 m away from the sample. Apo and ADP-HSET samples of 50 μL each, concentrated to 3.0 mg/mL in their respective SEC buffers, were loaded onto a Shodex™ KW-404 SEC column (Shodex™, Munich, Germany) mounted on an Agilent 1200 HPLC, prior to entering the quartz capillary for X-ray exposure. A total of 619 one-second exposures were collected for each sample at 4 °C.

The overall scattering profiles along the SEC chromatogram of each sample were represented as a plot of intensity "log I(q)" vs scattering vector "q" in the B21 beamline’s custom software ScÅtter-4^44^, from which the signal corresponding to the buffer alone was subtracted. For each separate exposure within the chromatogram of each sample, the Guinier region of the scattering curve was carefully inspected to select the regime corresponding to a consistent radius of gyration (R_g_). The scattering curves of the selected exposures were then scaled and averaged. Further analysis was performed in PRIMUS from the ATSAS v3.2.1 suite^45^ (EMBL, Hamburg, Germany) where the radius of gyration (R_g_) and scattering intensity at angle zero (I(0)) of the samples were determined using the Guinier analysis^24^. The I(0) value was then used to calculate the molecular weight of the sample. Subsequently, the scattering profile was used to calculate a dimensionless Kratky plot (normalised to I(0) and R_g_) to assess the structural stability of the two forms of HSET^46^. This was followed by the computation of an Indirect Fourier transform (IFT) to obtain a pair-wise distance distribution “P(r)” function that was adjusted to ensure a smooth drop-off of the function at the maximum dimension “D_max_” of the molecule^47^. Dummy atom 3D models were computed from the P(r) function using ten rounds of DAMIF algorithm, followed by averaging using DAMAVER and refinement by DAMIN software to generate a single reconstruction^48^.

### Negative stain EM Sample Preparation, Data Collection and Processing

Respective apo and ADP-bound Strep_2_-HSET samples stored at 4 °C were diluted in SEC running buffer composed of 20 mM HEPES pH 7.5, 400 mM NaCl, 1 mM TCEP, 5 % Glycerol up to a concentration of 0.7 μM followed by further dilution into an EM buffer consisting of 20 mM HEPES pH 7.5, 100 mM NaCl to a final concentration of 0.2 μM. The diluted HSET samples (3 μL) were applied on glow-discharged (PELCO easiGlow™, Ted Pella Inc., USA) 300-mesh Copper Quantifoil™ grids-R1.2/1.3 (SPT Labtech Ltd, Hertfordshire, UK) coated with a thin layer of carbon support film and incubated for 60 seconds at room temperature. The grids were washed twice in distilled water and twice in 2 % (w/v) Uranyl acetate. Each step was followed by manual blotting with Whatman™ No. 1 filter paper, and the stained grids were air-dried before loading into the microscope. The negatively stained grids were imaged on a FEI Tecnai F20 microscope (Thermofisher Scientific, Waltham, USA) equipped with a field emission gun operating at 200kV and a TVIPS F416 CMOS detector (TVIPS GmbH, Gauting, Germany). Images were collected 1 to 2 μm under focus at a magnification of 50,000x (corresponding to a pixel size of 1.73 Å), with a dose rate of 35-45 electrons per Å^2^ and 1-second exposure.

The negative stain EM datasets of apo and ADP-HSET were converted to MRC micrographs using the EM2EM tool in the IMAGIC suite^49^ and imported into RELION v3.1.3^50^ for CTF estimation using CTFFind v4.1.14^51^. Particle-picking was performed in crYOLO v1.8.4^25^ using a model that was trained from 12 micrographs comprising 200 manually picked particles. HSET particles were picked with a diameter of 240 Å and extracted in RELION with a box size of 300 pixels (520 Å) after downsampling by a factor of 2. The extracted particles were subjected to multiple rounds of reference-free 2D classifications using an angular sampling frequency of 3° and a 20-pixel translational search range traversed in 2-pixel steps. A selection of 5000 particles from the negative stain classes were used to generate ab-initio 3D maps in C1 symmetry using a circular mask of diameter 300 Å. The maps were used as references to reclassify the data in 2D by the approach explained in^52^ to extract unique views. Particles from a selection of the reference-based 2D classes were then classified in 3D into 3 classes for apo-HSET and 2 classes for ADP-HSET using the ab-initio reference and a suitable custom mask with a map extension and a soft-edge of 6 pixels each. The particles were aligned in 3D using an angular sampling frequency of 3.7° and translational search range of 5 pixels in 1-pixel steps. The maps of the classes were subsequently refined by the homogeneous refinement algorithm in cryoSPARC v 3.3^26^ using the respective stack of particles of each class and the custom mask used for the classification.

### CryoEM Sample Preparation and Data Collection

A CryoEM specimen was prepared by diluting ADP-bound Strep_2_-HSET to a concentration of 0.35 µM in the EM buffer. The diluted sample was applied onto glow-discharged Copper Quantifoil™ R1.2/1.3 grids coated with a thin layer of carbon support film inside a FEI Vitrobot Mark IV (Thermo Fisher) maintained at 4 °C and >95% humidity. Following an incubation for 10 seconds, the specimen was blotted for 3 seconds with a blot force of +3 and then plunged into liquid ethane at liquid N_2_ temperature. Cryo-grids were imaged on a FEI Titan Krios G3i (Thermo Fisher), equipped with a BioQuantum K3 direct detector and an in-column BioQuantum 967 GIF Quantum LS Energy Filter (Gatan, Inc., Pleasanton, USA). Three exposures were acquired in every foil hole at 0.5 μm under focus with a dose of 70 electrons per Å^2^ and a total exposure time of 2.67 seconds. Movies contained 53 frames and were acquired in super-resolution mode at a magnification of 130,000x which corresponded to an unbinned pixel size of 0.335 Å. Imaging was performed using a Volta Phase Plate (VPP), with 97-102 exposures collected per position of the VPP. Data collection was facilitated using EPU software (Thermo Fisher).

### CryoEM Data Processing

CryoEM movies were imported into RELION v3.1.3 and corrected for beam-induced motion using 4 by 4 patches and a B-factor of 150 in RELION’s implementation of MotionCorr2^53^. The corrected frames were dose-weighted, aligned, and summed into MRC micrographs, which were binned by a factor of 2 for further processing, making the pixel size 0.67 Å. Micrograph CTF parameters were estimated by CTFFindv4.1.18^51^. Micrographs were selected based on the following parameters: a defocus range of -0.3 to -0.8 μm, phase shifts between 0.3 and 0.7π rad, and an estimated resolution greater than 10 Å. Prior to picking particles in crYOLO v1.8.4^54^, a set of 12 movies was used to create a custom JANNI^54^ denoising model. The resulting denoised images were then used to train a crYOLO picking model on manually picked particles from 36 micrographs acquired in the phase shift range of ∼0.5π rad. A diameter of 220 Å was used to pick coordinates which were subsequently extracted from the selected micrographs in RELION with a box of size 600 pixels (400 Å) and down sampled by a factor of 3. Iterative reference-free 2D classification was performed for three rounds without a mask followed by a final round using a circular mask of 200 Å diameter. The classifications used an angular sampling frequency of 3° and a translational range of 10 pixels covered in 1-pixel steps. A subset of 20,000 particles from a selection of 2D classes showing high resolution details was used to create an ab-initio 3D reference map with a circular 200 Å diameter mask. The reference map was used in the 3D alignment of 91,000 particles corresponding to all views of HSET, using RELION’s Class3D algorithm with the coarse sampling parameters that were used to generate the ab-initio 3D map. The particle stack was subjected to multiple cycles of alignment, introducing finer sampling parameters in each run until the resolution of the map did not improve further. The aligned particle stack from the final run was classified in 2D with no alignment and compared to 2D projections of the refined map. Psi angles of classes that deviated by more than 60° from the reference projection were modified to impose the most common orientation, prior to a final 3D refinement using a custom mask with a soft-edge of 3 pixels. The resulting 8 Å map was sharpened using the tight-target mode in DeepEMhancer^33^.

### Structure determination of the HSET motor domain

Crystals of the HSET motor domain were grown at 12 °C in sitting drops composed of 0.3 µL protein solution (10 mg/mL HSET motor domain, 50 mM Tris pH 7.5, 200 mM NaCl, 2 mM TCEP, 5% (v/v) glycerol, 1 mM ADP, 0.1 mM MgCl_2_) plus 0.3 µL reservoir solution (0.1 M Bis-Tris propane pH 7.5, 3.5 M NaCl). Crystals appeared within 48 hours and were harvested in cryoprotection buffer (reservoir solution + 25% ethylene glycol) and flash frozen in liquid nitrogen.

X-ray data were collected at beamline I04-1, Diamond Light Source (Harwell Science and Innovation Campus, Didcot, UK). Crystals belonged to space group P4_1_22 and diffracted to a resolution of 1.9 Å. Datasets were integrated with DIALS^55^ and scaled and merged with AIMLESS^56^. Structures were solved by molecular replacement using PHASER^57^ with a publicly available HSET structure (PDB ID: 5WDH) with ligand and water molecules removed used as a search model. The structure was manually corrected and rebuilt in COOT^58,59^ and refined with BUSTER^60^ in iterative cycles. Ligand restraints were generated with GRADE^61^ and MOGUL^62^. The quality of the structure was assessed with MOLPROBITY^63,64^. Data collection and refinement statistics are presented in Table S2.

### Modelling and Flexible Fitting

A composite model of the full-length HSET dimer was generated using an AlphaFold v2.0^22^ prediction of the coiled-coil stalk and a 1.9 Å in-house crystal structure of the ADP-bound HSET motor domain. The dimeric stalk, comprising residues 201-310 of respective HSET monomers, was fitted into the 8 Å cryoEM density map using NAMDINATOR^28^. The ADP-bound crystal structure of the HSET motor domain, consisting of residues 311-673, was used for rigid body fitting into each of the two motor domains A and B within the HSET homodimer with the UCSF Chimera’s Fit-In-Map tool^29^. To deal with the difference in the quality of cryoEM density of the two motor domains (motor-A and motor-B), we performed a comparative fitting analysis using the three reported crystal structures of monomeric (PDB ID: 2NCD) and dimeric (PDB IDs: 1CZ7 and 1N6M) kinesin-14 Ncd. While two copies of the monomeric 2NCD structure were fitted independently into the HSET dimer density, the 1CZ7 and 1N6M dimer Ncd structures were fitted based on an optimal fit of their respective motor-A domains, thereby constraining the position of their motor-B domains. We then superimposed the crystal structure of the ADP-bound HSET motor domain onto the three similar positions of motor-A and onto each of the three unique positions of motor-B and used them as starting positions for UCSF Chimera’s Fit-In-Map optimisation algorithm. For motor-A, this yielded a nearly identical fit, with similar and high correlation coefficients, which was used to construct the composite model of the FL-HSET dimer. For motor-B, the optimised position based on the 2NCD structure was used based on the correlation coefficients of the optimised fit of motor-B, as well as the structural context of the fitted position.

Due to the resolution of the cryoEM map, the connections between the motor domains and their respective stalk domains were not modelled. Prior to real space refinement in PHENIX v1.21^34^, we truncated the side chains of all residues, except glycines, to their Cβ-atoms. The refinement procedure involved a geometry regularization of the stalk domains, while restraining the secondary structure and Ramachandran bond angles, combined with a rigid body refinement of the motor domains.

## Abbreviations

HSET: human spleen, embryo and testes
MTs: microtubules
ADP: Adenosine diphosphate
CA: centrosome amplification
VPP: Volta Phase Plate
FL: Full length
TNBC: Triple Negative Breast Cancer
NSCLC: Non-Small Cell Lung Carcinoma.

## Data Availability

Atomic coordinates and structure factors for the crystal structures of the HSET motor domain can be accessed using PDB ID code 35NX. The cryo-EM reconstruction generated in this study has been deposited in the Electron Microscopy Data Bank under accession code EMD-*****. The corresponding structural model generated in this study have been deposited in the Worldwide Protein Data Bank under the accession code PDB****.

## Acknowledgements

This work was supported by Cancer Research UK grant number C309/A8274 and the Institute of Cancer Research. We are grateful to Dr. Harry Saville from the ICR for performing the ADP-Glo assay. We extend our thanks to the staff of the Diamond Light Source beamline I24 for their help during X-ray crystallography data collection, and Dr. Katsuaki Inoue from the B21 beamline at Diamond Light Source for help with SAXS experiments, Dr. Nora B. Cronin, facility manager of LonCEM for her help and guidance in the VPP data collection on the Titan Krios, and Dr. Chris Richardson for computer support.

## Author contributions

V.R., Y.-V.L.B., C.F.R., E.M. and R.V.M. conceived the study, designed the experiments, analysed and interpreted the data, and wrote the manuscript. V.R. and F.B. collected and processed negative stain EM and cryoEM data. S.H. determined the crystal structure of the HSET motor domain used to construct the composite HSET model. C.McA. assisted in the design, expression and purification of HSET constructs. All authors read and approved the final manuscript.

## SUPPLEMENTARY INFORMATION

**Table S1:** Negative stain and cryoEM statistics for FL-HSET.

| Protein | FL Apo-HSET |  | FL ADP-HSET | FL ADP-HSET |
|---|---|---|---|---|
| EMDB code | - |  | - | xxxx |
| PDB code | - |  | - | xxxx |
| *Data Collection* |  |  |  |  |
| Type of experiment | Negative staining EM |  |  | CryoEM |
| Microscope | FEI Tecnai F20<br>(Thermo Fisher) |  |  | FEI Titan Krios G3i<br>(Thermo Fisher) |
| Detector | F416 CMOS (TVIPS) |  |  | Gatan K3 (Ametek/ Gatan) |
| Energy Filter details:<br>1. Make (position)<br>2. Slit Width (eV) | NA |  |  | 1. BioQuantum 967 GIF Quantum LS (Post-column)<br>2. 20 |
| Microscope Accelerating Voltage (keV) | 200 |  |  | 300 |
| Total dose (e-/Å<sup>2</sup>) | 35-45 |  |  | 70 |
| Exposure time (sec) | 1 |  |  | 2.67 |
| Defocus range (µm) | 1-2 µm |  |  | 0.5 µm |
| Pixel Size (Å) | 1.73 |  |  | 0.335 (super-resolution) |
| Phase Plate | No |  |  | Volta Phase Plate (VPP) |
| *Data processing* |  |  |  |  |
| Number of Micrographs | 1100 |  | 800 | 12000 |
| Particle picking software | crYOLO v1.8.4 |  |  |  |
| Extraction:<br>1. Binning<br>2. Binned pixel size (Å)<br>3. Box size (pixels) | 1. 2x<br>2. 3.46<br>3. 300 |  | 1. 2x<br>2. 3.46<br>3. 300 | 1. 3x<br>2. 2.01<br>3. 150 |
| Initial particles | 100,121 |  | 84,736 | 362,575 |
| Final particle count in Refined 3D map | 22,173 (Type-K conformer) | 19,696 (Type-S conformer) | 20,013 | 91,868 |
| Processing software: | RELION v3.1.3 |  |  |  |
| 3D Refinement Software | CryoSPARC v3.3 |  |  | RELION v3.1.3 |
| Resolution at FSC 0.143 | 16 Å (Type-K) | 18 Å (Type-S) | 18 Å | 8 Å |
| Symmetry | C1 (Asymmetric homodimer) |  |  |  |
| Map sharpening method | NA |  |  | DeepEMhancer<br>(tight target model) |
| *Model building* |  |  |  |  |
| RMSD:<br>1. Bond length (Å)<br>2. Bond angle (˚) | NA |  |  | 1. 0.010<br>2. 1.517 |
| Ramachandran (%):<br>1. Favoured<br>2. Allowed<br>3. Outliers |  |  |  | 1. 96.30<br>2. 3.70<br>3. 0 |
| Other Outliers (%):<br>1. CaBLAM<br>2. Cß<br>3. Rotamer<br>4. Cis proline/general |  |  |  | 1. 0.25<br>2. 0<br>3. NA<br>4. 0/0 |
| Clashscore |  |  |  | 4.34 |
| Molprobity score |  |  |  | 1.46 |

**Table S2:** Crystallographic data collection and refinement statistics for the HSET motor domain.

| Protein construct | HSET motor domain |
|---|---|
| Ligand | ADP |
| PDB code | 35NX |
| *Crystal* |  |
| Space group | P 4<sub>1</sub>22 |
| Unit cell dimensions (a/b/c in Å) | 63.701/63.701/240.996 |
| Unit cell angles (α/β/γ in °) | 90/90/90 |
| *Data collection and processing* |  |
| Beamline | DLS I24 |
| Wavelength (Å) | 0.9686 |
| Integration program | DIALS |
| Reduction program | AIMLESS |
| Resolution range (Å) | 49.91 – 1.90 (1.94 – 1.90) |
| Number of unique reflections<sup>a</sup> | 40483 (2539) |
| Completeness<sup>a</sup> | 100 (100) |
| Redundancy<sup>a</sup> | 13.3 (13.6) |
| R<sub>merge</sub> (%)<sup>a</sup> | 8.0 (265.8) |
| I/σ(I)<sup>a</sup> | 12.8 (0.8) |
| CC<sub>1/2</sub> <sup>a, b</sup> | 0.999 (0.669) |
| *Refinement* |  |
| Program | BUSTER |
| R<sub>work</sub> (%) | 21.27 |
| R<sub>free</sub> (%) | 23.46 |
| Number of residues | 320 |
| Number of water molecules | 242 |
| Average B-factor (Å<sup>2</sup>) | 62.81 |
| Ramachandran favoured (%) | 99.35 |
| Ramachandran outliers (%) | 0 |
| RMSD bonds (Å) | 0.012 |
| RMSD angles (°) | 1.534 |

<sup>a</sup> Values between brackets are for the highest resolution shell.
<sup>b</sup> Half-dataset correlation coefficient, see: Karplus, P. A.; Diederichs, K. Linking crystallographic model

S1. Production and Purification of Strep_2_-HSET

S1A. Amino-acid sequence of Strep_2_-HRV 3C-HSET MGSAWSHPQFEKGGGSGGGSGGSAWSHPQFEKASLEVLFQGPHMDPQRSPLLEVKGNIELKRPLIKAPSQLPLSGSRLKRRPDQMEDGLEPEKKRTRGLGATTKITTSHPRVPSLTTVPQTQGQTTAQKVSKKTGPRCSTAIATGLKNQKPVPAVPVQKSGTSGVPPMAGGKKPSKRPAWDLKGQLCDLNAELKRCRERTQTLDQENQQLQDQLRDAQQQVKALGTERTTLEGHLAKVQAQAEQGQQELKNLRACVLELEERLSTQEGLVQELQKKQVELQEERRGLMSQLEEKERRLQTSEAALSSSQAEVASLRQETVAQAALLTEREERLHGLEMERRRLHNQLQELKGNIRVFCRVRPVLPGEPTPPPGLLLFPSGPGGPSDPPTRLSLSRSDERRGTLSGAPAPPTRHDFSFDRVFPPGSGQDEVFEEIAMLVQSALDGYPVCIFAYGQTGSGKTFTMEGGPGGDPQLEGLIPRALRHLFSVAQELSGQGWTYSFVASYVEIYNETVRDLLATGTRKGQGGECEIRRAGPGSEELTVTNARYVPVSCEKEVDALLHLARQNRAVARTAQNERSSRSHSVFQLQISGEHSSRGLQCGAPLSLVDLAGSERLDPGLALGPGERERLRETQAINSSLSTLGLVIMALSNKESHVPYRNSKLTYLLQNSLGGSAKMLMFVNISPLEENVSESLNSLRFASKVNQCVIGTAQANRK

S1B. Primers for PCR of Strep_2_-HSET

**Forward-** 5’ TTCCAGGGTCCCCATATGGATCCGCAGAGGTCCCCCC 3’

**Reverse-** 5’ TAGGCCTTTGAATTCTCACTTCCTGTTGGCCTGAGCAGTAC 3’

**Figure S1:**
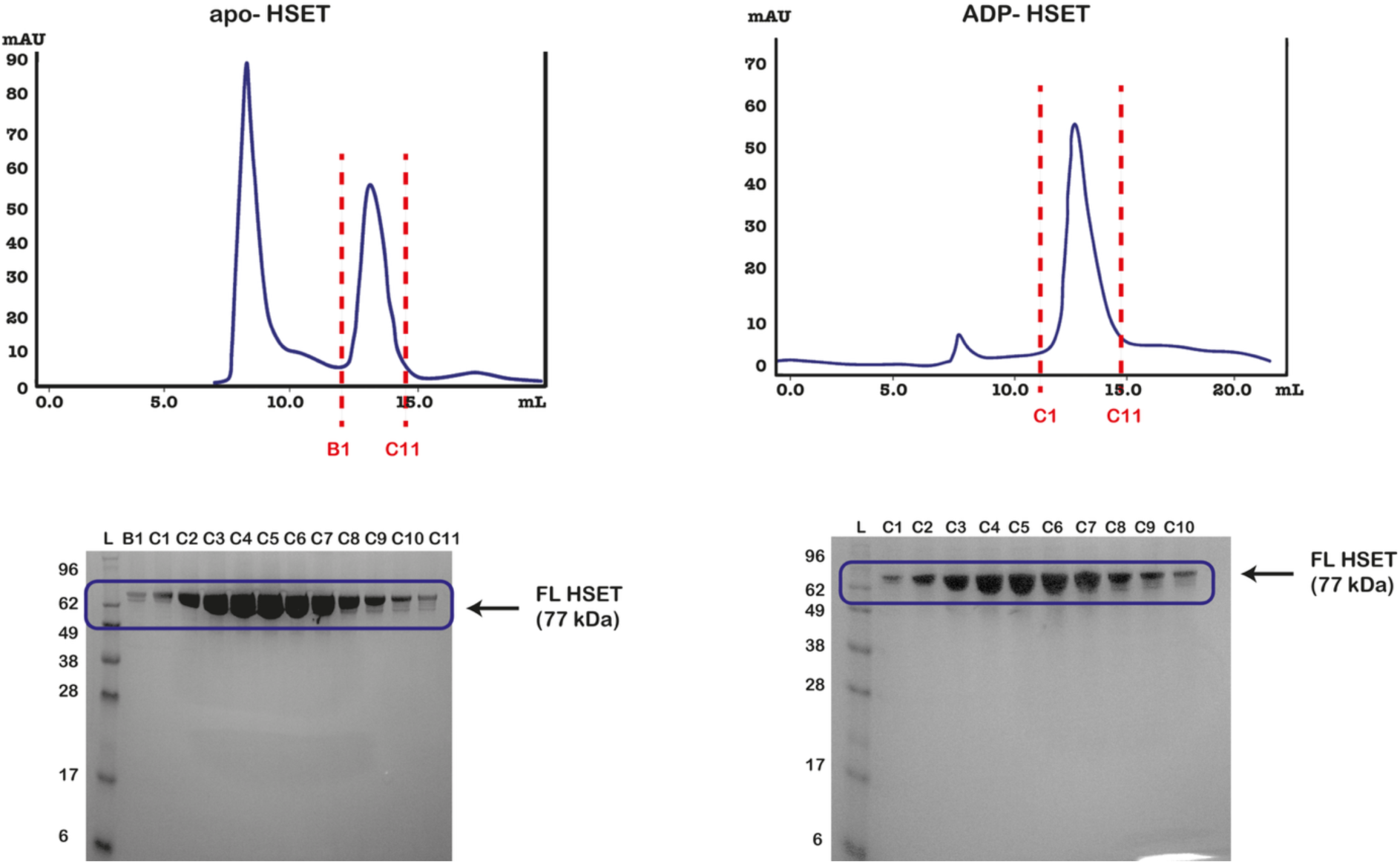
Purification of Strep_2_-HSET. Top panel shows the purification of apo- and ADP-bound HSET by Size Exclusion Chromatography using a Superose 6 Increase 10/300 column; the chromatograms of each step show absorbance in mAU (Y-axis) plotted against the volume in ml (X-axis). The eluted fractions were analysed by SDS-PAGE; the red dashed lines on the chromatograms depict the range of eluted fractions that were loaded on the gel; L-molecular weight ladder.

**Figure S2:**
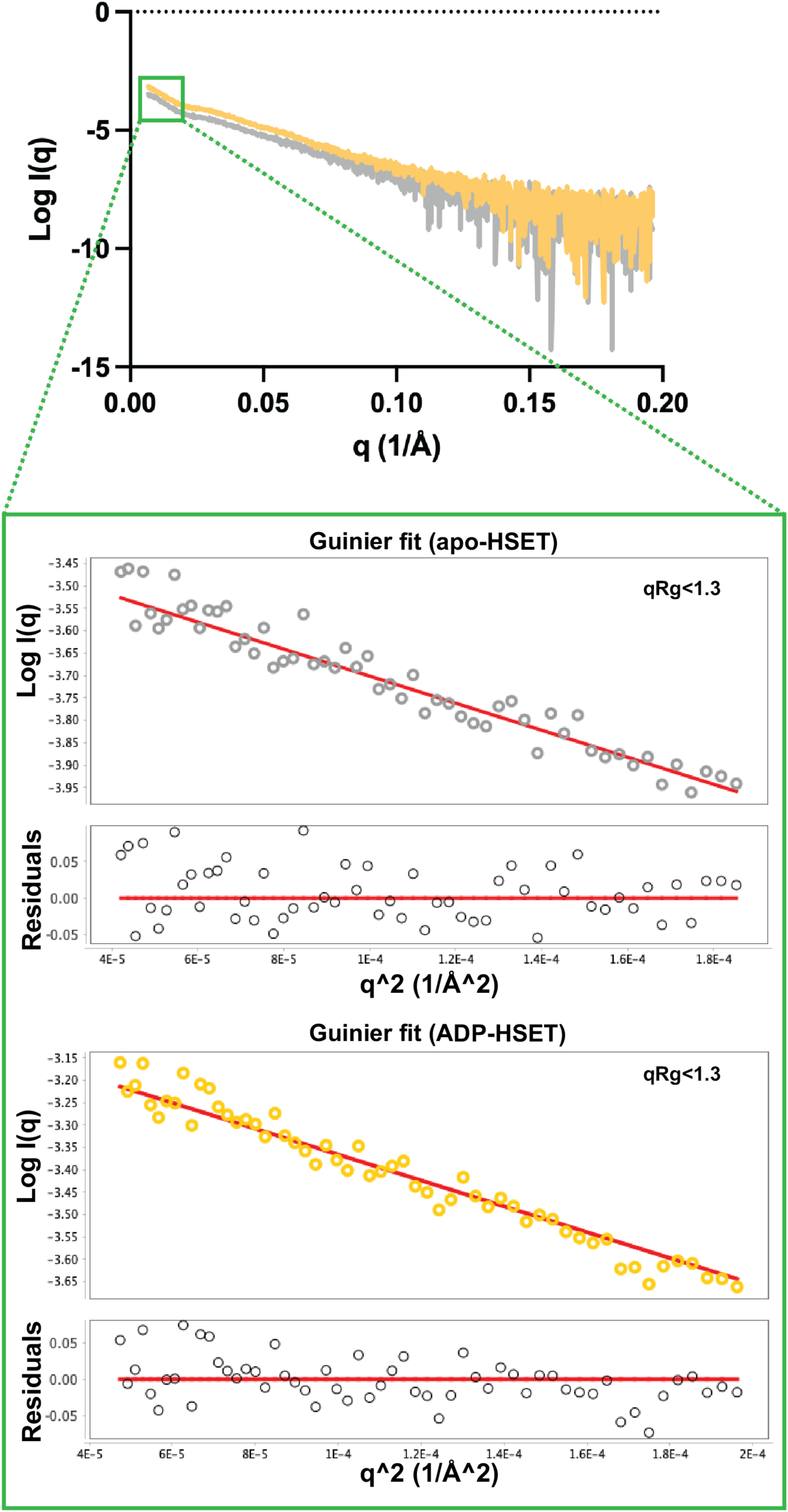
SEC-SAXS Scattering curves and Guinier plots. (top) Overlay of the scaled scattering curves showing logarithmic intensity ‘log I(q)’ as a function of scattering angle ‘q (1/Å)’ from averaged and subtracted data of apo-(grey) and ADP-bound (gold) FL Strep2-HSET. (bottom) Inset showing the linear fit of Log I(q) plotted against square of scattering angle ‘q^2^ (Å^2^)’ and residuals in the low-scattering angle Guinier approximation regime (qRg <1.3) used to calculate radius of gyration ‘Rg’ in real-space as shown table 1.

**Figure S3:**
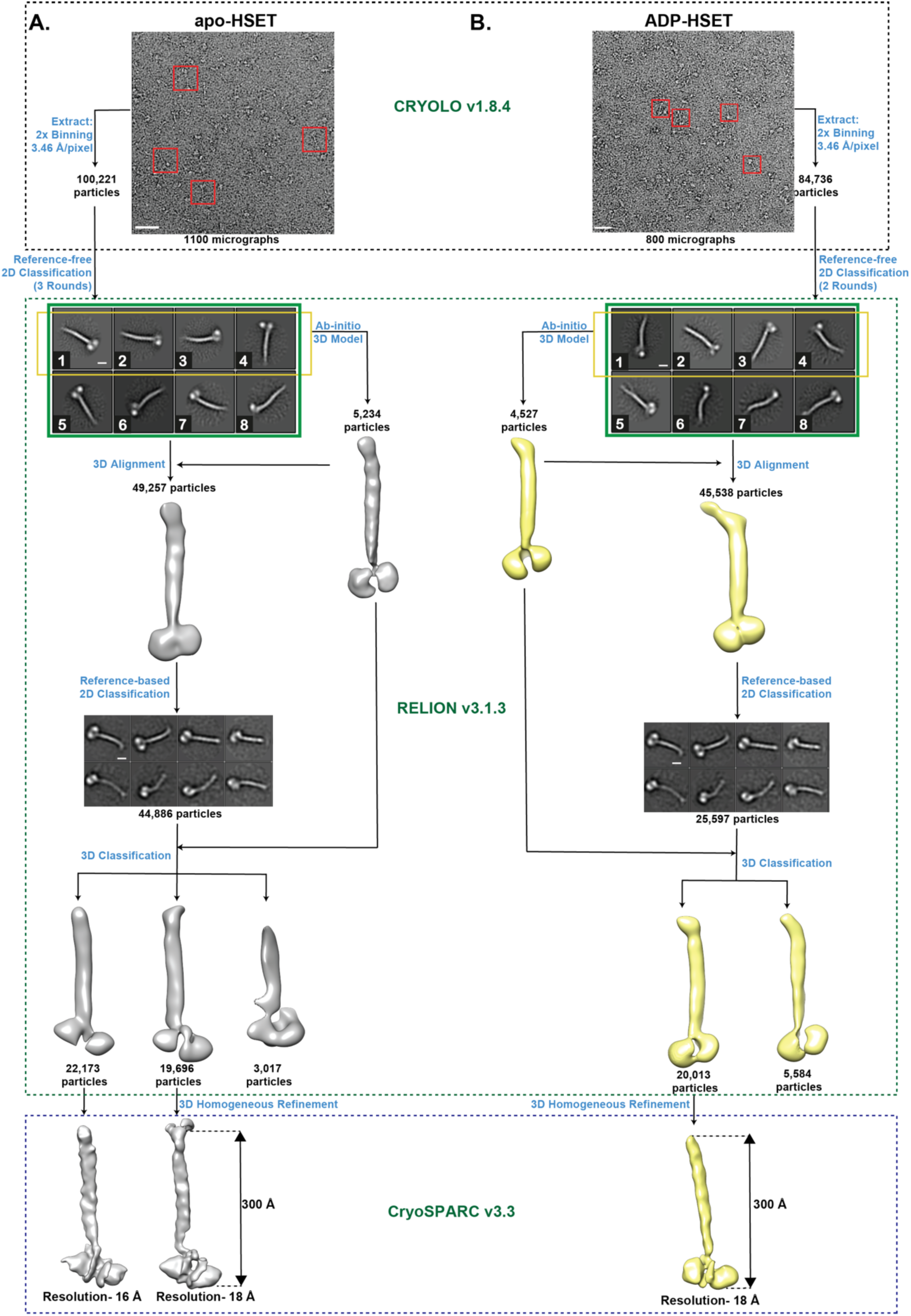
Negative stain EM of FL-HSET. Flow diagram showing the data processing workflow for (A) apo-HSET and (B) ADP-HSET obtained by negative stain EM using Tecnai F20, with steps highlighted in blue and parameters in green. Representative micrographs shown with scale bar (300 Å); particles matching the appearance of a “stick with a terminal bulb or dumbbell” were picked by training crYOLO and extracted in RELION for further processing; the extracted molecular images were initially subjected to multiple rounds of unmasked reference-free 2D classification (scalebar – 60Å) and removal of particles corresponding to off-target classes. Particles from the classes with the highest resolution were used to generate an ab-initio 3D model, which was used for a reference-based 3D alignment of the remaining particles from the 2D classes; these 3D aligned particles were reclassified in 2D without alignment (reference-based 2D classification) to recover unique views. A selection of particles from the best reference-based 2D classes (scalebar – 60Å) were classified in 3D using the ab-initio reference and a custom mask into three classes (apo) and two classes (ADP), three of which showed features that were consistent with the appearance of HSET and were thus refined in cryoSPARCv3.3 to produce the two apo-HSET conformations at 16 Å and 18 Å respectively and one ADP-HSET structure at 18 Å, each showing a total length of HSET up to 300 Å.

**Figure S4:**
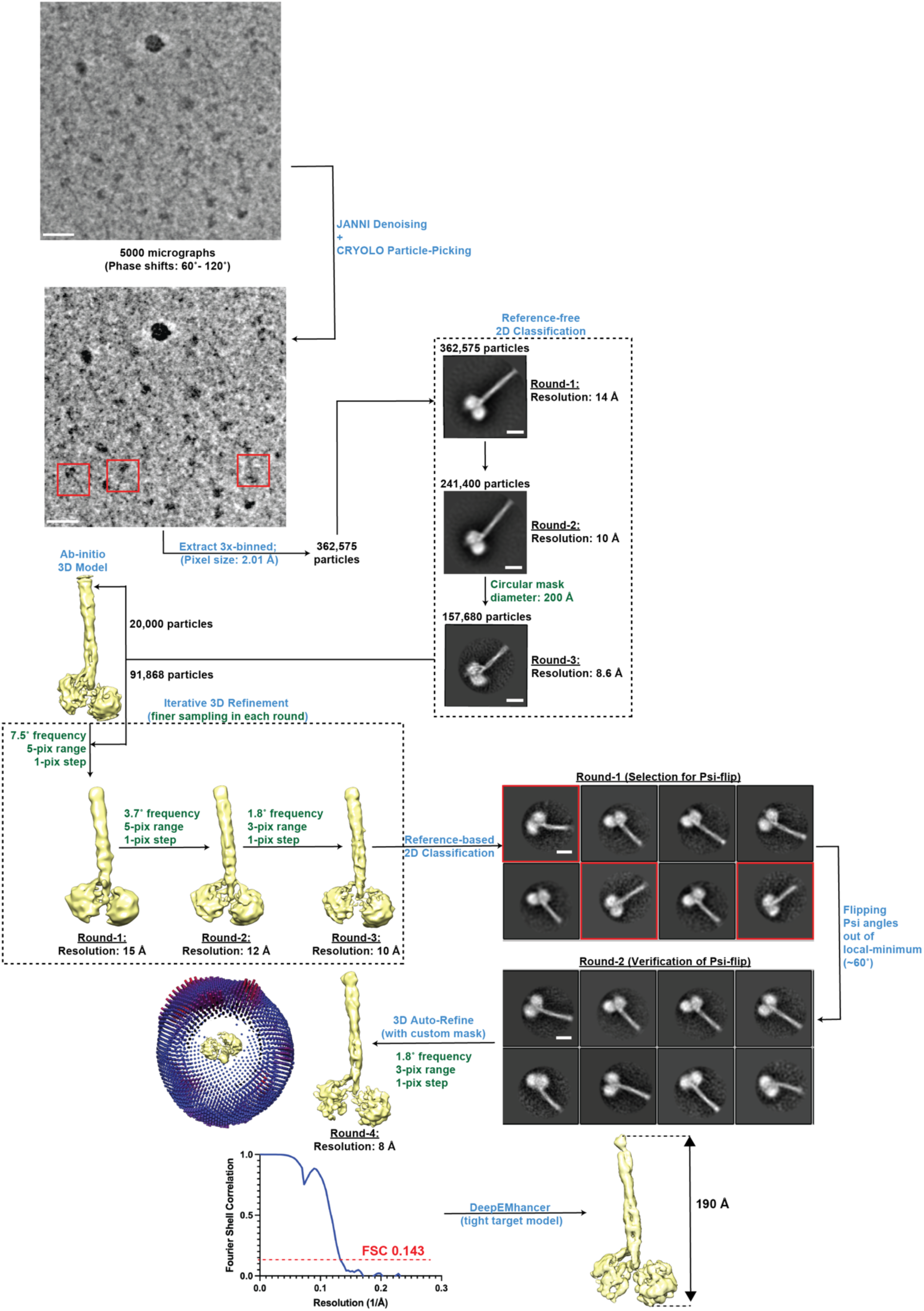
CryoEM data processing of FL ADP-HSET. Flow diagram showing the data processing workflow for ADP-HSET obtained by cryoEM using VPP-Titan Krios at LonCEM, with steps highlighted in blue and parameters in green. Representative micrograph with scalebar (300 Å) collected using a phase shift of ∼0.5π rad (90°) shown (top) prior to denoising and picking (bottom). Micrographs were filtered based on phase shift resulting in 5000 usable micrographs (phase shifts 60°-120°). Despite the visibility derived from phase contrast, further denoising using a custom JANNI model was necessary to facilitate crYOLO picking. Picked coordinates were extracted and binned 3x in RELION, where they were initially subjected to two rounds of unmasked reference-free 2D classification followed by the application of a circular mask of diameter 200 Å, which improved the resolution to 8.6 Å (best class of each round shown with scalebar of 75 Å); this mask was consistently used in all subsequent steps. Particles from the classes with the highest resolution were used to generate an ab-initio 3D model at a resolution of 9 Å (right). Our novel approach to align HSET particles in 3D involved increasing the sampling frequency gradually over multiple rounds of 3D refinement using the ab-initio model as a reference such that the orientations of one iteration as priors for the second iteration and so on; convergence is reached when the visual detail does not improve further. This refined map is used to re-classify its constituent particles in 2D while preserving their alignments; resultant 2D classes shown with scalebar (75Å) still contains a few misaligned particles (red boxes); the Psi angle of these particles was manually increased by an arbitrary value of 60° to force them out of their local minimum; they were then re-refined in 3D with the rest of the particles minimising the searches to a local range of 10 Å which fixed their orientation as shown and yielded an improved 3D map at 8 Å resolution; (bottom, right) angular distribution shows and FSC shown; the map was sharpened using the tight-target mode of DeepEMhancer^33^.

**Figure S5:**
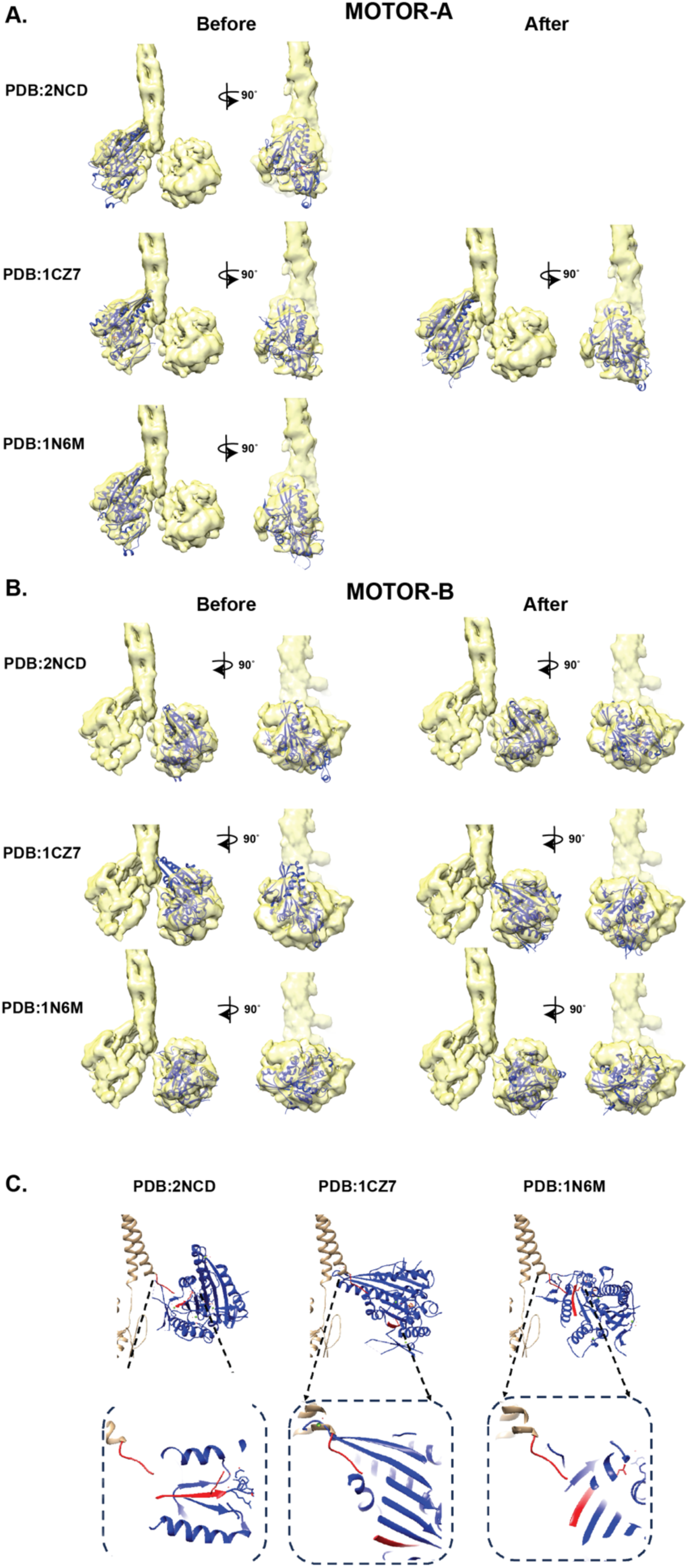
Comparative modelling analysis of FL-HSET motor-B. Orthogonal views before and after fitting (A) HSET motor-A and (B) HSET motor-B into the cryoEM density; Initial positions of motors were obtained from each of the three Ncd structures shown, motor-B was constrained by the fit of motor-A; all fitting was performed using UCSF Chimera’s Fit-In-Map tool. (C) Five residues from the C-terminus of the stalk and N-terminus of the motor domain B are highlighted (**red**) to show orientation of the fitted motor-B domains with respect to the stalk in each of the three fitted models.

## References

1 Basto, R. et al. Centrosome amplification can initiate tumorigenesis in flies. Cell 133, 1032–1042 (2008). 10.1016/j.cell.2008.05.039

2 D’Assoro, A. B., Lingle, W. L. & Salisbury, J. L. Centrosome amplification and the development of cancer. Oncogene 21, 6146–6153 (2002). 10.1038/sj.onc.1205772

3 Quintyne, N. J., Reing, J. E., Hoffelder, D. R., Gollin, S. M. & Saunders, W. S. Spindle multipolarity is prevented by centrosomal clustering. Science 307, 127–129 (2005). 10.1126/science.1104905

4 She, Z. Y. & Yang, W. X. Molecular mechanisms of kinesin-14 motors in spindle assembly and chromosome segregation. J Cell Sci 130, 2097–2110 (2017). 10.1242/jcs.200261

5 Patel, N. et al. Integrated genomics and functional validation identifies malignant cell specific dependencies in triple negative breast cancer. Nat Commun 9, 1044 (2018). 10.1038/s41467-018-03283-z

6 Kwon, M. et al. Mechanisms to suppress multipolar divisions in cancer cells with extra centrosomes. Genes Dev 22, 2189–2203 (2008). 10.1101/gad.1700908

7 Kleylein-Sohn, J. et al. Acentrosomal spindle organization renders cancer cells dependent on the kinesin HSET. J Cell Sci 125, 5391–5402 (2012). 10.1242/jcs.107474

8 De, S., Cipriano, R., Jackson, M. W. & Stark, G. R. Overexpression of kinesins mediates docetaxel resistance in breast cancer cells. Cancer Res 69, 8035–8042 (2009). 10.1158/0008-5472.CAN-09-1224

9 Pannu, V. et al. HSET overexpression fuels tumor progression via centrosome clustering-independent mechanisms in breast cancer patients. Oncotarget 6, 6076–6091 (2015). 10.18632/oncotarget.3475

10 Grinberg-Rashi, H. et al. The expression of three genes in primary non-small cell lung cancer is associated with metastatic spread to the brain. Clin Cancer Res 15, 1755–1761 (2009). 10.1158/1078-0432.CCR-08-2124

11 Chavali, P. L. et al. A CEP215-HSET complex links centrosomes with spindle poles and drives centrosome clustering in cancer. Nat Commun 7, 11005 (2016). 10.1038/ncomms11005

12 Lockhart, A. & Cross, R. A. Origins of reversed directionality in the ncd molecular motor. EMBO J 13, 751–757 (1994). 10.1002/j.1460-2075.1994.tb06317.x

13 Hirokawa, N. & Noda, Y. Intracellular transport and kinesin superfamily proteins, KIFs: structure, function, and dynamics. Physiol Rev 88, 1089–1118 (2008). 10.1152/physrev.00023.2007

14 Reinemann, D. N., Norris, S. R., Ohi, R. & Lang, M. J. Processive Kinesin-14 HSET Exhibits Directional Flexibility Depending on Motor Traffic. Curr Biol 28, 2356–2362 e2355 (2018). 10.1016/j.cub.2018.06.055

15 Mountain, V. et al. The kinesin-related protein, HSET, opposes the activity of Eg5 and cross-links microtubules in the mammalian mitotic spindle. J Cell Biol 147, 351–366 (1999). 10.1083/jcb.147.2.351

16 Myers, S. M. & Collins, I. Recent findings and future directions for interpolar mitotic kinesin inhibitors in cancer therapy. Future Med Chem 8, 463–489 (2016). 10.4155/fmc.16.5

17 Watts, C. A. et al. Design, synthesis, and biological evaluation of an allosteric inhibitor of HSET that targets cancer cells with supernumerary centrosomes. Chem Biol 20, 1399–1410 (2013). 10.1016/j.chembiol.2013.09.012

18 Saint-Dizier, F. et al. Discovery of 2-(3-Benzamidopropanamido)thiazole-5-carboxylate Inhibitors of the Kinesin HSET (KIFC1) and the Development of Cellular Target Engagement Probes. J Med Chem 66, 2622–2645 (2023). 10.1021/acs.jmedchem.2c01591

19 Yang, B. et al. Discovery of potent KIFC1 inhibitors using a method of integrated high-throughput synthesis and screening. J Med Chem 57, 9958–9970 (2014). 10.1021/jm501179r

20 Park, H. W. et al. Structural basis of small molecule ATPase inhibition of a human mitotic kinesin motor protein. Sci Rep 7, 15121 (2017). 10.1038/s41598-017-14754-6

21 Danev, R. & Baumeister, W. Cryo-EM single particle analysis with the Volta phase plate. Elife 5 (2016). 10.7554/eLife.13046

22 Jumper, J. et al. Highly accurate protein structure prediction with AlphaFold. Nature 596, 583–589 (2021). 10.1038/s41586-021-03819-2

23 Gao, K., Oerlemans, R. & Groves, M. R. Theory and applications of differential scanning fluorimetry in early-stage drug discovery. Biophys Rev 12, 85–104 (2020). 10.1007/s12551-020-00619-2

24 Receveur-Brechot, V. & Durand, D. How random are intrinsically disordered proteins? A small angle scattering perspective. Curr Protein Pept Sci 13, 55–75 (2012). 10.2174/138920312799277901

25 Wagner, T. et al. SPHIRE-crYOLO is a fast and accurate fully automated particle picker for cryo-EM. Commun Biol 2, 218 (2019). 10.1038/s42003-019-0437-z

26 Punjani, A., Rubinstein, J. L., Fleet, D. J. & Brubaker, M. A. cryoSPARC: algorithms for rapid unsupervised cryo-EM structure determination. Nat Methods 14, 290–296 (2017). 10.1038/nmeth.4169

27 Danev, R., Tegunov, D. & Baumeister, W. Using the Volta phase plate with defocus for cryo-EM single particle analysis. Elife 6 (2017). 10.7554/eLife.23006

28 Kidmose, R. T. et al. Namdinator - automatic molecular dynamics flexible fitting of structural models into cryo-EM and crystallography experimental maps. IUCrJ 6, 526–531 (2019). 10.1107/S2052252519007619

29 Pettersen, E. F. et al. UCSF Chimera--a visualization system for exploratory research and analysis. J Comput Chem 25, 1605–1612 (2004). 10.1002/jcc.20084

30 Sablin, E. P. et al. Direction determination in the minus-end-directed kinesin motor ncd. Nature 395, 813–816 (1998). 10.1038/27463

31 Kozielski, F., De Bonis, S., Burmeister, W. P., Cohen-Addad, C. & Wade, R. H. The crystal structure of the minus-end-directed microtubule motor protein ncd reveals variable dimer conformations. Structure 7, 1407–1416 (1999). 10.1016/s0969-2126(00)80030-1

32 Yun, M. et al. Rotation of the stalk/neck and one head in a new crystal structure of the kinesin motor protein, Ncd. EMBO J 22, 5382–5389 (2003). 10.1093/emboj/cdg531

33 Sanchez-Garcia, R. et al. DeepEMhancer: a deep learning solution for cryo-EM volume post-processing. Commun Biol 4, 874 (2021). 10.1038/s42003-021-02399-1

34 Afonine, P. V. et al. Real-space refinement in PHENIX for cryo-EM and crystallography. Acta Crystallogr D Struct Biol 74, 531–544 (2018). 10.1107/S2059798318006551

35 Yamagishi, M. et al. Structural Basis of Backwards Motion in Kinesin-1-Kinesin-14 Chimera: Implication for Kinesin-14 Motility. Structure 24, 1322–1334 (2016). 10.1016/j.str.2016.05.021

36 Shibata, S. et al. Structural transitions in kinesin minus-end directed microtubule motility. bioRxiv (2024). 10.1101/2024.07.29.605428

37 Petrov, P. N. et al. Laser phase plate improves structure determination of small proteins by cryo-EM. Science 393, 195–199 (2026). 10.1126/science.aeh0665

38 Hirose, K., Lockhart, A., Cross, R. A. & Amos, L. A. Nucleotide-dependent angular change in kinesin motor domain bound to tubulin. Nature 376, 277–279 (1995). 10.1038/376277a0

39 Wendt, T. G. et al. Microscopic evidence for a minus-end-directed power stroke in the kinesin motor ncd. EMBO J 21, 5969–5978 (2002). 10.1093/emboj/cdf622

40 Endres, N. F., Yoshioka, C., Milligan, R. A. & Vale, R. D. A lever-arm rotation drives motility of the minus-end-directed kinesin Ncd. Nature 439, 875–878 (2006). 10.1038/nature04320

41 Foster, K. A., Mackey, A. T. & Gilbert, S. P. A mechanistic model for Ncd directionality. J Biol Chem 276, 19259–19266 (2001). 10.1074/jbc.M008347200

42 Foster, K. A. & Gilbert, S. P. Kinetic studies of dimeric Ncd: evidence that Ncd is not processive. Biochemistry 39, 1784–1791 (2000). 10.1021/bi991500b

43 Schmidt, T. G., Koepke, J., Frank, R. & Skerra, A. Molecular interaction between the Strep-tag affinity peptide and its cognate target, streptavidin. J Mol Biol 255, 753–766 (1996). 10.1006/jmbi.1996.0061

44 Rambo, R. P. & Tainer, J. A. Bridging the solution divide: comprehensive structural analyses of dynamic RNA, DNA, and protein assemblies by small-angle X-ray scattering. Curr Opin Struct Biol 20, 128–137 (2010). 10.1016/j.sbi.2009.12.015

45 Manalastas-Cantos, K. et al. ATSAS 3.0: expanded functionality and new tools for small-angle scattering data analysis. J Appl Crystallogr 54, 343–355 (2021). 10.1107/S1600576720013412

46 Durand, D. et al. NADPH oxidase activator p67(phox) behaves in solution as a multidomain protein with semi-flexible linkers. J Struct Biol 169, 45–53 (2010). 10.1016/j.jsb.2009.08.009

47 Konig, S., Svergun, D., Koch, M. H., Hubner, G. & Schellenberger, A. Synchrotron radiation solution X-ray scattering study of the pH dependence of the quaternary structure of yeast pyruvate decarboxylase. Biochemistry 31, 8726–8731 (1992). 10.1021/bi00152a007

48 Franke, D. & Svergun, D. I. DAMMIF, a program for rapid ab-initio shape determination in small-angle scattering. J Appl Crystallogr 42, 342–346 (2009). 10.1107/S0021889809000338

49 van Heel, M., Harauz, G., Orlova, E. V., Schmidt, R. & Schatz, M. A new generation of the IMAGIC image processing system. J Struct Biol 116, 17–24 (1996). 10.1006/jsbi.1996.0004

50 Zivanov, J. et al. New tools for automated high-resolution cryo-EM structure determination in RELION-3. Elife 7 (2018). 10.7554/eLife.42166

51 Rohou, A. & Grigorieff, N. CTFFIND4: Fast and accurate defocus estimation from electron micrographs. J Struct Biol 192, 216–221 (2015). 10.1016/j.jsb.2015.08.008

52 Lee, B. G. et al. Cryo-EM structures of holo condensin reveal a subunit flip-flop mechanism. Nat Struct Mol Biol 27, 743–751 (2020). 10.1038/s41594-020-0457-x

53 Zheng, S. Q. et al. MotionCor2: anisotropic correction of beam-induced motion for improved cryo-electron microscopy. Nat Methods 14, 331–332 (2017). 10.1038/nmeth.4193

54 Wagner, T. & Raunser, S. The evolution of SPHIRE-crYOLO particle picking and its application in automated cryo-EM processing workflows. Commun Biol 3, 61 (2020). 10.1038/s42003-020-0790-y

55 Winter, G. et al. DIALS: implementation and evaluation of a new integration package. Acta Crystallogr D Struct Biol 74, 85–97 (2018). 10.1107/S2059798317017235

56 Evans, P. Scaling and assessment of data quality. Acta Crystallogr D Biol Crystallogr 62, 72–82 (2006). 10.1107/S0907444905036693

57 McCoy, A. J. et al. Phaser crystallographic software. J Appl Crystallogr 40, 658–674 (2007). 10.1107/S0021889807021206

58 Emsley, P. & Cowtan, K. Coot: model-building tools for molecular graphics. Acta Crystallogr D Biol Crystallogr 60, 2126–2132 (2004). 10.1107/S0907444904019158

59 Winn, M. D. et al. Overview of the CCP4 suite and current developments. Acta Crystallogr D Biol Crystallogr 67, 235–242 (2011). 10.1107/S0907444910045749

60 Bricogne G., B. E., Brandl M., Flensburg C., Keller P., Paciorek W., Roversi P., Sharff A., Smart O.S., Vonrhein C., Womack T.O. (Global Phasing Ltd, Cambridge, United Kingdom, 2018).

61 Smart O.S., W. T. O., Sharff A., Flensburg C., Keller P., Paciorek W., Vonrhein C., Bricogne G. (Global Phasing Ltd, Cambridge, United Kingdom, 2011).

62 Bruno, I. J. et al. IsoStar: a library of information about nonbonded interactions. J Comput Aided Mol Des 11, 525–537 (1997). 10.1023/a:1007934413448

63 Chen, V. B. et al. MolProbity: all-atom structure validation for macromolecular crystallography. Acta Crystallogr D Biol Crystallogr 66, 12–21 (2010). 10.1107/S0907444909042073

64 Davis, I. W. et al. MolProbity: all-atom contacts and structure validation for proteins and nucleic acids. Nucleic Acids Res 35, W375–383 (2007). 10.1093/nar/gkm216

